# cytoTAILOR for annotation-informed phenotyping of cyclic immunofluorescence images in Inflammatory Bowel Disease biopsies

**DOI:** 10.64898/2026.11.29.769942

**Authors:** Cody C. Rounds, Taelor J. Ekstrom, Jocelyn A. Jones, Chloe M. Young, Elizabeth Thai, Molly Thomas, Gregory J. Baker, Summer L. Gibbs, Melissa H. Wong

## Abstract

**Significance:** Cyclic immunofluorescence (cyCIF) approaches are used to phenotype cellular populations in tissue but are challenged by differences in protein marker expression contrast, background, and spatial localization within the cell. These differences are particularly consequential for immune cell identities that are frequently delineated by discrete levels of classification markers.

**Objective:** We developed cytoTAILOR, an annotation-informed analysis pipeline that selects features and classifiers for each biomarker using expert-labeled cells from the data being analyzed. As proof-of-principle, we applied cytoTAILOR to cyclic immunofluorescence images of inflammatory bowel disease biopsies to map immune populations within histologically defined compartments.

**Approach:** Seven tissue specimens from four patients were interrogated with cyCIF probes, and digitally scanned, providing 17 image scenes. Registered, background-corrected fluorescence images were linked to cell annotation and serial-section histopathologic assessment. An adaptive search evaluated measured features, including marker intensity, local background and signal localization, together with representations learned by variational autoencoders (VAE), and convolutional neural networks (CNN) as phenotyping platforms. For each endpoint, we selected the configuration that maximized mean patient F1 minus its standard deviation, favoring high performance with less variation between patients, and compared the final configurations with locally optimized CellSighter and Nimbus platforms on matched development cells.

**Results:** CytoTAILOR combined biomarker-specific classifiers to map epithelial and immune populations across the biopsy cohort and achieved the highest average F1 across nine endpoints. Patient-mean F1 was 94.2 +/- 1.7%, compared with 90.1 +/- 0.4% for CellSighter and 87.5 +/- 2.0% for Nimbus. Matched tissue application produced predictions 618,547 cells across 17 scenes. Histology-linked analysis identified compartment-associated immune patterns, including a higher CD103^+^ T cell fraction in carcinoma than in the same patient’s non-dysplastic mucosa across all three methods. This proof-of-principle pilot study focused on developing the analytical pipeline and biological comparisons are purely exploratory.

**Conclusions:** CytoTAILOR integrates optical preprocessing, annotation-informed model selection and spatial phenotype to map immune cell populations to histologically defined compartments in tissue. In IBD, this opens a path to identifying immune features that distinguish inflamed mucosa, dysplasia, and carcinoma. By adapting cell classification to biomarkers in each cyCIF panel, the pipeline extends this approach to studying tissue remodeling across a broader spectrum of human disease.

## 1. Introduction

Crosstalk between epithelial and immune cells shapes tissue homeostasis, repair, and disease. Studying this crosstalk in human tissue requires identification of present cell populations and definition of their spatial organization relative to one another within histologically defined regions. Multiplexed imaging captures the protein expression and spatial information needed for these analyses, but assigning cell identities remains challenging because biomarkers within a single panel can differ in signal intensity, background, and subcellular localization across discrete tissue biopsies. This experimental and biological heterogeneity creates a need for an analytical pipeline that quantitatively evaluates which features and classifiers are optimal for each biomarker, combines biomarker calls into biologically defined cell identities, and maps those identities back to the tissue.

Inflammatory bowel disease (IBD) illustrates the need to connect cellular phenotypes with spatial pathology. Ulcerative colitis and Crohn’s disease differ in the distribution of intestinal involvement, and diagnostic guidance recommends obtaining biopsies from the ileum and each colonic segment, including the rectum, with at least two samples per site [1]. In patients with colonic IBD, a central biological question is how immune populations are organized across inflamed mucosa, dysplasia, and carcinoma. Longitudinal spatial profiling of IBD biopsies has identified altered immune-epithelial organization associated with dysplasia, including differences in CD8^+^ T cell localization [2]. These observations support measuring both cellular identity and position within histologically defined compartments.

Although each pinch biopsy provides limited tissue, studies sampling multiple bowel sites and visits can produce large datasets. For example, a longitudinal IBD study generated approximately one million single-cell transcriptomes from 216 biopsies across 41 participants, and a recent spatial atlas encompassed more than 100 tissue sections over three million cells [3, 4]. Furthermore, a study of archived formalin-fixed paraffin-embedded (FFPE) samples were used to find associations between cellular spatial neighborhoods and vedolizumab response [5]. Multiplexed imaging offers a way to measure many proteins within the same tissue section while largely retaining this spatial information. Realizing this opportunity at cohort scale requires phenotyping workflows that consistently map cell identities to tissue compartments while reducing repeated manual classification. Automated, annotation-informed analysis can therefore support the expansion of spatial profiling to larger patient cohorts for clinically informative studies of IBD biology.

Cyclic immunofluorescence (cyCIF) enables multiplexed protein detection in a single tissue section through repeated rounds of antibody staining, fluorescence imaging, and signal removal [6]. By reusing fluorescence detection channels across cycles, cyCIF accommodates large antibody detection panels while preserving tissue architecture and spatial relationships between cells. We have developed two approaches for signal removal: oligonucleotide-conjugated antibodies paired with photocleavable imaging strands and directly labeled antibodies that incorporate a polyethylene glycol spacer and a photocleavable linker (PEG-PCL) [7, 8]. These approaches allow epithelial and immune cell populations to be interrogated in their spatial context within the same tissue section, conserving limited biopsy or specimen material.

Translating multiplexed images into reliable cellular identities remains a central analytical challenge. Conventional workflows quantify biomarker intensities within segmented cells and use gating or clustering to define populations [9]. Image-based methods can also capture features such as cell morphology and signal localization. MORPHAEUS uses a variational autoencoder (VAE) to learn representations of cellular morphology and tissue organization without phenotype labels during representation learning [10]. Supervised methods use annotated examples to learn defined classifications, such as convolutional neural networks (CNNs). CellSighter classifies cells from multiplexed image patches, whereas Nimbus predicts cellular biomarker positivity at the single-cell level [11, 12]. These methods provide complementary approaches to interpret multiplexed images, making the choice of representation and classifier an important aspect of analysis.

Biomarkers within the same panel can differ substantially in image characteristics. Antigen abundance, antibody performance, subcellular localization, autofluorescence, and acquisition conditions affect the contrast between positive and negative cells. A signal from a neighboring cell can also contribute to measurements assigned to the cell of interest [11, 12]. Consequently, intensity measurements may be sufficient for some biomarkers, whereas others may benefit from information about signal localization, local background, or cellular morphology. These differences become especially consequential when several biomarkers define a single immune cell identity. For example, classifying a CD4^+^ T cell requires correctly resolving CD45, CD3 and CD4 expression, and an error in any of these biomarkers can compromise the final cell assignment. This creates a need to evaluate phenotyping performance at both the individual biomarker and combined phenotype levels.

The IBD-associated disease axis provides a setting in which to apply this approach. Chronic intestinal inflammation is associated with an increased risk of colorectal neoplasia, and dysplasia is an important precursor lesion [13, 14]. Reactive epithelial changes can overlap morphologically with neoplastic atypia [14]. Linking multiplexed images to histopathology allows immune cells populations to be mapped to hematoxylin and eosin (H&E)-defined regions and provides a basis for examining how their composition varies across the inflammation-dysplasia-carcinoma spectrum.

Here, we introduce cytoTAILOR (Tissue Annotation-Informed Learning for Optimized Recognition, **Fig. 1**), an automated, annotation-informed analytical pipeline that uses domain-expert cell annotations to select phenotyping methods for a given cyCIF dataset. Following image preprocessing and segmentation cytoTAILOR evaluates measured features and learned image representations, selects a representation and classifier for each biomarker, and combines biomarker predictions using defined lineage rules. In this proof-of-principle study, we apply the cytoTAILOR pipeline to IBD biopsies, benchmark its phenotyping performance against locally optimized CellSighter and Nimbus analytical tools, and assess its feasibility for mapping immune cell populations to histologically defined compartments. The objective of this work is to identify effective phenotyping configurations for the studied imaging dataset and use them to extract cellular and spatial information from limited biopsy material.

**Figure 1.**
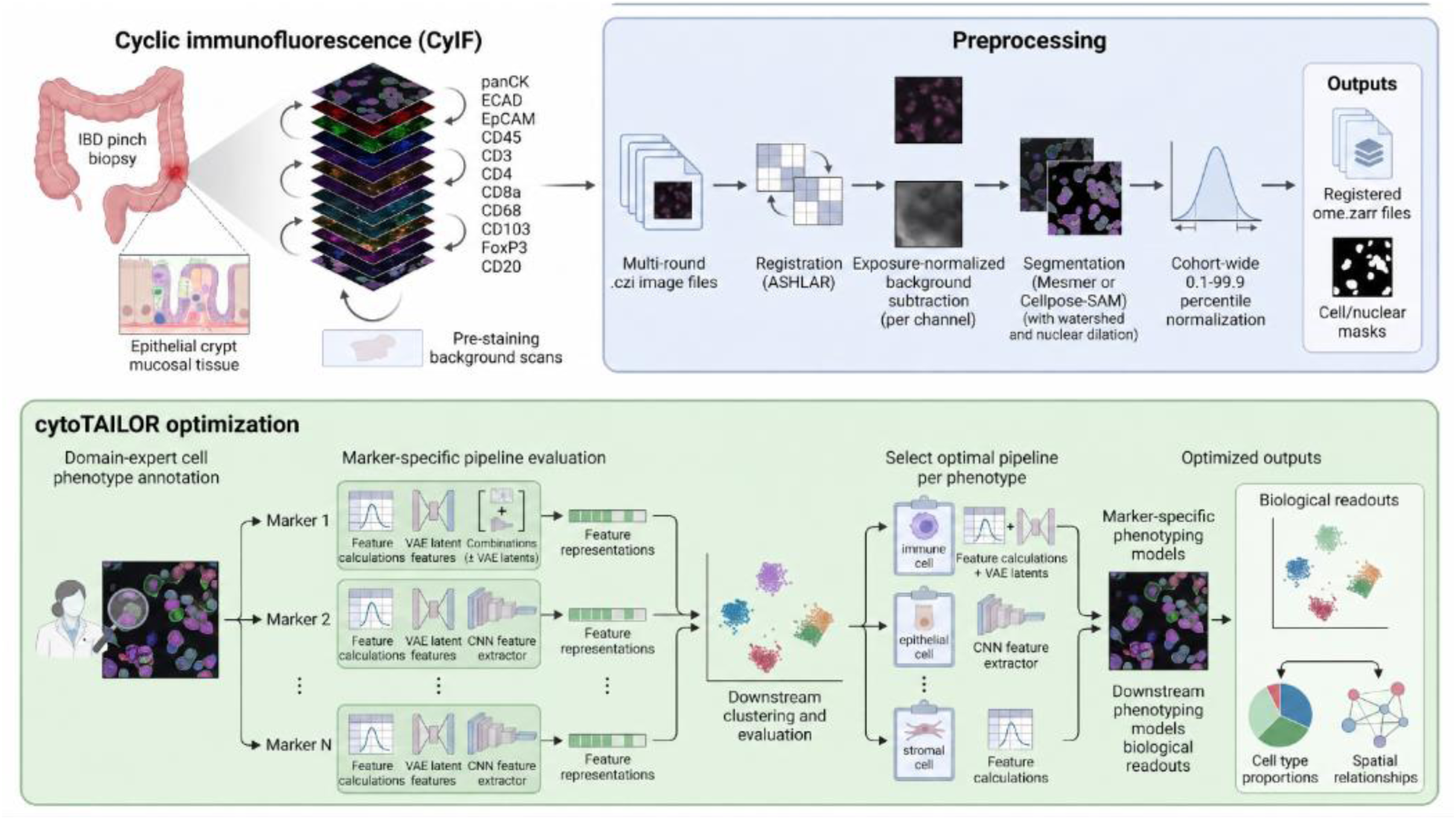
CytoTAILOR end-to-end workflow for generating interpretable spatial phenotypes from multiplexed tissue imaging. Patient-specific marker panels are applied through cyclic immunofluorescence, followed by image preprocessing, cellular segmentation, and biomarker normalization. CytoTAILOR optimization utilizes domain expert-generated annotations to inform the iterative optimization of cellular phenotyping, producing spatially resolved and biologically interpretable cell classifications from complex tissue specimens. Image generated via Biorender.

## 2. Materials and Methods

### 2.1 Human Tissue

Human tissue specimens were collected and analyzed under approved protocols in accordance with the ethical requirements and regulations of the institutional review board at Oregon Health & Science University (OHSU). Five-micrometer FFPE sections from IBD patient pinch biopsies were obtained as patient-disassociated samples from the OHSU Knight BioLibrary or under the approved OHSU IRB protocol #22198. The study included seven specimens from four patients and multiple biopsies from each patient (**Table 1**). Two serial sections from each tissue block were analyzed: one for H&E staining with pathologist annotation, and one for cyCIF analyses.

### 2.2 Antibody Conjugation

Primary and secondary antibodies were conjugated to fluorophores containing a 10-unit PEG-PCL via N-hydroxysuccinimide (NHS) ester reactions using a molar excess of 5–10 fluorophore to antibody molecules (**Table 2**), following the direct-labeling approach described previously [8]. The reaction was carried out in slightly basic (approximately pH 8) 1× PBS for 3 hours with shaking at room temperature. Amicon 0.5 mL 10 kDa spin filters (Merck Millipore, Burlington, MA) were used for purification. Conjugation ratios were calculated using the maximum absorbance at 280 nm for the antibody and the maximum absorbance of each Alexa Fluor (AF) dye. All PEG-PCL-AF conjugates were tested for functionality in tissues with known biomarker positivity before use in cyCIF experiments.

### 2.3 Cyclic Immunofluorescence (cyCIF) Staining

FFPE tissue sections for cyCIF staining were baked overnight at 55 °C, then for 30 minutes at 65°C before deparaffinization with three xylene washes and rehydration through graded ethanol baths (100% twice, followed by 95%, 70% and 50%). Tissue underwent bleaching with 5% H₂O₂ and 27 mM NaOH in 1× PBS for 30 minutes while exposed to light. Antigen retrieval was performed for 30 minutes in citrate buffer at 100 °C and 10 minutes in Tris-HCl buffer at 100 °C, followed by cooling to 25 °C with deionized water. Before antibody staining, tissue was counterstained with DAPI and coverslipped with Fluoromount-G to capture background tissue autofluorescence as round 0.

Slides were incubated with blocking buffer containing 2% bovine serum albumin in 1× PBS at 25 °C for 30 minutes. One to four protein targets were probed during each staining round. PEG-PCL-fluorophore antibody conjugates (**Table 2**) were diluted in blocking buffer to 15–30 µg/mL and applied to each specimen overnight at 4 °C in a humidified chamber protected from light. The donkey anti-mouse PEG-PCL-fluorophore conjugate was diluted to 0.35 µM and incubated in the dark at 25 °C for 1 hour following round 1 staining. Three 5-minute PBS washes followed antibody incubation, and DAPI counterstaining for 5 minutes at 25 °C concluded each staining round.

Specimens were coverslipped with Fluoromount-G and imaged using a Zeiss AxioScan Z1 microscope (Carl Zeiss AG, Oberkochen, Germany). Focus ranges were determined for each sample and exposure times for each antibody. Following imaging, fluorescent signal was cleaved by exposure to ultraviolet (UV) light for 15 minutes. Slides were soaked in 1× PBS for coverslip removal and washed three times for 5 minutes to remove cleaved fluorophores before the next staining round. The final staining paradigms across rounds 0-7 can be seen in **Table S1**.

### 2.4 Histopathological annotation

H&E images were acquired at 20× magnification. Disease regions were annotated with QuPath [15] and coordinates for regions of interest (ROIs) were extracted for downstream analysis using custom python code. Dysplasia and carcinoma were assessed using cytological and architectural features consistent with established classification principles [14]. Specifically, low-grade dysplasia was defined as cytologic atypia manifested by nuclear hyperchromasia, enlargement, elongation, and stratification. Architectural atypia compatible with low-grade dysplasia was defined as minimally crowded colonic crypts without evidence of surface maturation. Increased mitotic figures were considered compatible with but not essential for identification of low-grade dysplasia. High-grade dysplasia cytologic features may include enlarged, ovoid, hyperchromatic, irregular nuclear membranes, and nuclear pleomorphism. Architectural atypia seen in high-grade include marked nuclear pseudostratification, loss of nuclear polarity, irregular crypt architecture (crypt branching/budding with or w/o cribiforming). Invasive adenocarcinoma was defined as the cytologic and architectural features of high-grade dysplasia with invasion beyond the muscularis mucosa into the submucosa with stromal desmoplasia. Brisk mitotic activity and necrosis were considered supportive of invasive carcinoma but not essential criteria.

### 2.5 Image registration and photometric preprocessing

Fluorescence tiles and imaging rounds were stitched and registered with ASHLAR using the DAPI channel [16]. ASHLAR estimated spatial shifts from the repeated DAPI images and applied the corresponding image transformations to the fluorescence channels from each round, aligning marker signals to a common tissue coordinate system. This same-section cycle registration was performed independent of the serial-section H&E–IF registration described below.

Background images were corrected for a detector offset of 100 integer units and scaled to the exposure time of the corresponding biomarker image. When background images were acquired before and after staining, their contributions were weighted by acquisition time. The estimated background was subtracted pixel by pixel from the offset-corrected biomarker image, and the result was clipped to the 16-bit range. DAPI images were not background-subtracted. Channel-specific weighting and fallback procedures are documented in the processing records.

For each biomarker, all samples were normalized using the same linear intensity scale. After adjustment to a common reference exposure, lower and upper intensity limits were estimated from cohort tissue measurements with outlier filtering, as described in the Supplementary Methods. Values between these limits were mapped to scaled linearly to the 16-bit range of 0– 65,535, and values below or above the limits were clipped to 0 or 65,535, respectively. Because these normalization limits were derived from the cohort, the patient-excluded analyses did not test preprocessing on an independent imaging batch.

### 2.6 Segmentation and target-centered features

Mesmer nuclear and whole-cell masks provided the reference cell identities used for matched comparison [17]. Calculated nuclear centroids linked annotations, image crops, measurements and spatial outputs. Candidate measurement regions included the Mesmer cell and nuclear masks, nuclear expansions of 1, 2, 3 and 5 µm, watershed settings of 2 and 5 µm, and Cellpose-SAM masks [18]. Membrane-aware inputs combined DAPI with a maximum projection of the epithelial channels and CD45.

Candidate features described marker intensity, local contrast, cell shape and the location of signal relative to the target cell. Targeted panels were analyzed for intensity within the cell, contrast with nearby background and neighboring cells, the fraction of bright pixels, and edge-to-core differences. Signal-ownership features assigned pixels to the nearest nucleus to reduce attribution of a neighboring cell’s signal to the target. Intensity transforms, region definitions, and the complete feature lists are provided in the Supplementary Methods. Each candidate configuration combined a measurement region, measured or learned features, and a classifier. Candidates were compared using predictions for the same Mesmer mask-derived target cells.

### 2.7 Annotation and phenotype definitions

Annotation of final cell phenotypes using the cyCIF imaging data was done by a team of two investigators: TJE did the initial annotation, followed by independent review of the annotations via CCR. This was done in a custom, napari-based Python interface that displayed the target cell, individual channels and surrounding tissue, with adjustable display levels and the nuclear centroid as an anchor point. The development reference contained 2,886 cells, and the common comparison set contained 2,823 eligible cells; unknown reference labels were excluded separately for each endpoint. The nine primary endpoints were epithelium (via panCK, ECAD and/or EpCAM positivity), CD45-supported immune identity, CD3^+^ T cell identity, CD20^+^ B cell identity, CD68^+^ myeloid identity, as well as CD4, CD8α, CD103 and FoxP3 marker decisions. Immune lineage designation required a positive CD45 parent cell decision and epithelial designation required a negative CD45 decision. Complete T-cell subtypes additionally required T cell identity supported by CD3 positivity.

For subtype discrimination, specificity was also evaluated among explicitly biomarker-negative annotated T cells. This tests a harder distinction than using predominantly epithelial or unrelated immune cells as negatives. Exact T-cell-profile accuracy required agreement on T cell identity and all three CD4, CD8α and CD103 states in the 84 cells with complete reference profiles. In biological analyses, FoxP3 expression was only assessed in cells already identified as CD45^+^CD3^+^CD4^+^.

### 2.8 Candidate models and project-specific selection

The initial pipeline optimization began with 664 candidate model entries and expanded to a cumulative catalogue of 3,277 entries through patient-based assessment and expansion of promising configurations. Optimization used a structured evaluation of predefined configurations. Promising configurations were expanded by varying the measurement region, feature set, classifier, image crop, and representation dimension; the process did not enumerate every possible combination.

The final internal-method selection considered 49 routes: 12 measurements, VAE and CNN routes, and 37 additional stored generic CNN configurations. Measurement-based routes used logistic regression, histogram gradient boosting, random forest or an equal average of logistic-regression and boosting probabilities. Learned-image features were evaluated alone or together with measurements. CNN variants used a common three-convolution backbone with different representation dimensions, crop sizes, masks, channel subsets, windowing, and measurement fusion. Eligibility was endpoint-specific because not every configuration had been evaluated for every stage. The final route catalogue and selected configurations are provided in **Tables S5-S7**. CellSighter and Nimbus were excluded from cytoTAILOR selection and evaluated as separate benchmarks.

We generated patient-excluded predictions by fitting model weights on three patients and applying them to the fourth, keeping all specimens from a patient together. Using the predictions from all four development patients, we selected one configuration and decision threshold per endpoint to maximize mean patient F1 minus its sample standard deviation (F1−SD). This objective favors high average performance with less variation between patients. Eligible candidates required at least 99% finite-score coverage per selection patient and an estimable F1 for every selection patient. Ties were resolved by higher mean F1, then lower SD, then a fixed ordering. Selected configurations and thresholds were frozen before tissue application.

### 2.9 Image models and published comparators

Unsupervised VAEs learned image representations from the full IF-channel stack. The use of morphology-aware VAE representations was completed via implementation of the MORPHAEUS toolbox [10]. Logistic classifiers mapped latent means, alone or concatenated with measured features, to annotated endpoints. Stage-specific inputs included nuclear, relevant-biomarker, target-mask, and neighborhood information. Supervised VAE and CNN routes added label-informed learning. The final CD68 CNN route used a logistic lineage classifier on its learned embedding, rather than a direct CNN softmax head. Architecture and training settings are provided in the Supplementary Methods.

Nimbus used the official pretrained expression model with study-specific neural-weight fine-tuning [12]. CellSighter used the official ResNet-based implementation adapted to the study channels, masks and partial labels, with ten-seed ensembles [11]. Its inputs were target-centered 60 × 60-pixel crops containing DAPI, eleven antibody channels and target/all-cell masks. Both methods used the same development annotations, patient grouping, source images, and evaluation cells as cytoTAILOR. Unknown annotations did not contribute negative training targets. Comparator settings and operating points were selected from patient-excluded development predictions using the same F1−SD objective. The methods retained their native input requirements and learning objectives; matching the evaluation did not require identical receptive fields or optimization budgets.

The primary comparison used locally optimized CellSighter and weight-fine-tuned Nimbus with common study lineage checks. CD45 was required for immune lineages, and conflicting lineage assignments remained unresolved. Fixed-setting comparisons were retained as supplementary controls: pretrained Nimbus used fixed preprocessing and cutoffs, whereas CellSighter was trained locally with fixed settings. Thus, the fixed-setting CellSighter control was not a zero-training model. Standalone biomarker decisions were distinguished from complete gated identities throughout.

### 2.10 Learning curves and statistical reporting

A separate VAE sensitivity study varied annotation availability independently of unlabeled image availability to assess the impact of training label quantity on the separability of the positive versus negative labels. The annotation experiment covered three channel groups, three crop sizes and five latent dimensions. The reconstruction model remained unsupervised. Nested random label subsets trained the downstream logistic readout and supported configuration and threshold selection using training patients. We varied the total number of annotated cells available per marker, using 5, 10, 50 and 100 total annotated cells where feasible followed by 5%, 10%, 20%, 40%, 60%, 80% and 100% of the available annotations. At each annotation count, we repeated the random selection of labelled cells three times. Results were averaged across the three repeats within each assessed patient and then across patients. A separate image-budget arm varied unlabeled images while holding classifier labels fixed. VAE training ran for up to 1,200 passes through the training images and stopped earlier when its unsupervised reconstruction objective no longer improved on reserved images from the training patients, where the objective function here was the reconstruction plus KL loss, evaluated every 5 epochs.

Performance was summarized by sensitivity, specificity, F1, precision (positive predictive value), negative predictive value, area under the receiver-operator characteristic curve (AUROC), average precision and trapezoidal precision-recall area under the curve (PR-AUC). These metrics address different errors: sensitivity measures positive-cell recovery; specificity measures negative-cell rejection; precision measures the reliability of positive calls; and F1 summarizes precision and recall. PR-based metrics complement AUROC when positive cells are uncommon [19]. Metrics were averaged across the nine endpoints within each patient and then across four patients; sample SD described between-patient variation. Pooled ROC and PR curves used matched cells with known reference labels and finite scores for every compared method. Average-precision lift was average precision divided by positive prevalence. Prediction coverage was reported separately.

Unresolved predictions counted as errors according to the reference label. For reference-positive cells, they counted as false negatives in sensitivity and F1 calculations. For reference-negative cells, they counted as false positives in specificity calculations. Precision and negative predictive value described resolved calls. Performance differences were summarized at the patient level rather than treating cells as independent replicates. Paired statistical tests accompanying the performance figures were interpreted as exploratory because the cohort included four patients, training sets overlapped, and model selection was informed by performance on the development data.

### 2.11 Mapping predicted cell identities to histological compartments

Predictions from patient-excluded models were mapped to the corresponding cell masks. Serial H&E and IF sections were aligned using gross section boundaries with an orientation-preserving similarity transform. Subsequent alignments were reviewed and manually adjusted where needed.

Histologic regions delineated by a pathologist on H&E were transferred to the corresponding IF images and reviewed at both higher and lower magnification to appreciate broader tissue scales. Biological analysis included five histologically defined compartments: non-dysplastic mucosa, stroma, immune-rich regions, low-grade dysplasia, and carcinoma. For each compartment, we analyzed cells inside the pathologist-annotated region together with cells within 20 μm outside its boundary. Analyses were restricted to regions supported by IF imaging and cells with unambiguous original compartment assignments. High-grade dysplasia and necrosis were excluded because their annotated regions contained too few cells for comparison.

### 2.12 Compartment composition and epithelial proximity

The optimal platform chosen per cell endpoint was applied to all the segmented cells within the mapped compartment of the IF-stained section. We calculated T cell, B cell, CD68^+^ myeloid and other-immune fractions among predicted CD45^+^ immune cells, and T cell marker-defined fractions among predicted T cells. FoxP3^+^ cells were additionally summarized among CD4^+^/CD8α^-^ T cells. Comparisons on a common all-cell denominator were also reported because immune and T cell denominators can differ between methods. Other immune included unresolved lineage assignments. Epithelial proximity was calculated from nuclear centroids to predicted epithelial-mask pixels, separating cells within 20 µm from those farther away. For cells within 20 μm of epithelium and those farther away, we calculated the ratio of T cells to CD68 myeloid cells and the percentage of T cells among the combined T cell and CD68^+^ myeloid populations.

## 3 Results

### 3.1 Selected phenotype-specific representations

Seven biopsies from four patients yielded 17 cyCIF image scenes. The workflow linked image preprocessing and cell segmentation to annotation-informed phenotyping and histological compartment analysis (**Fig. 1**). Representative IF images and corresponding epithelial and immune maps illustrate the tissue-wide outputs (**Fig. 2A-F**). We next examined the selected configurations and their performance.

**Figure 2.**
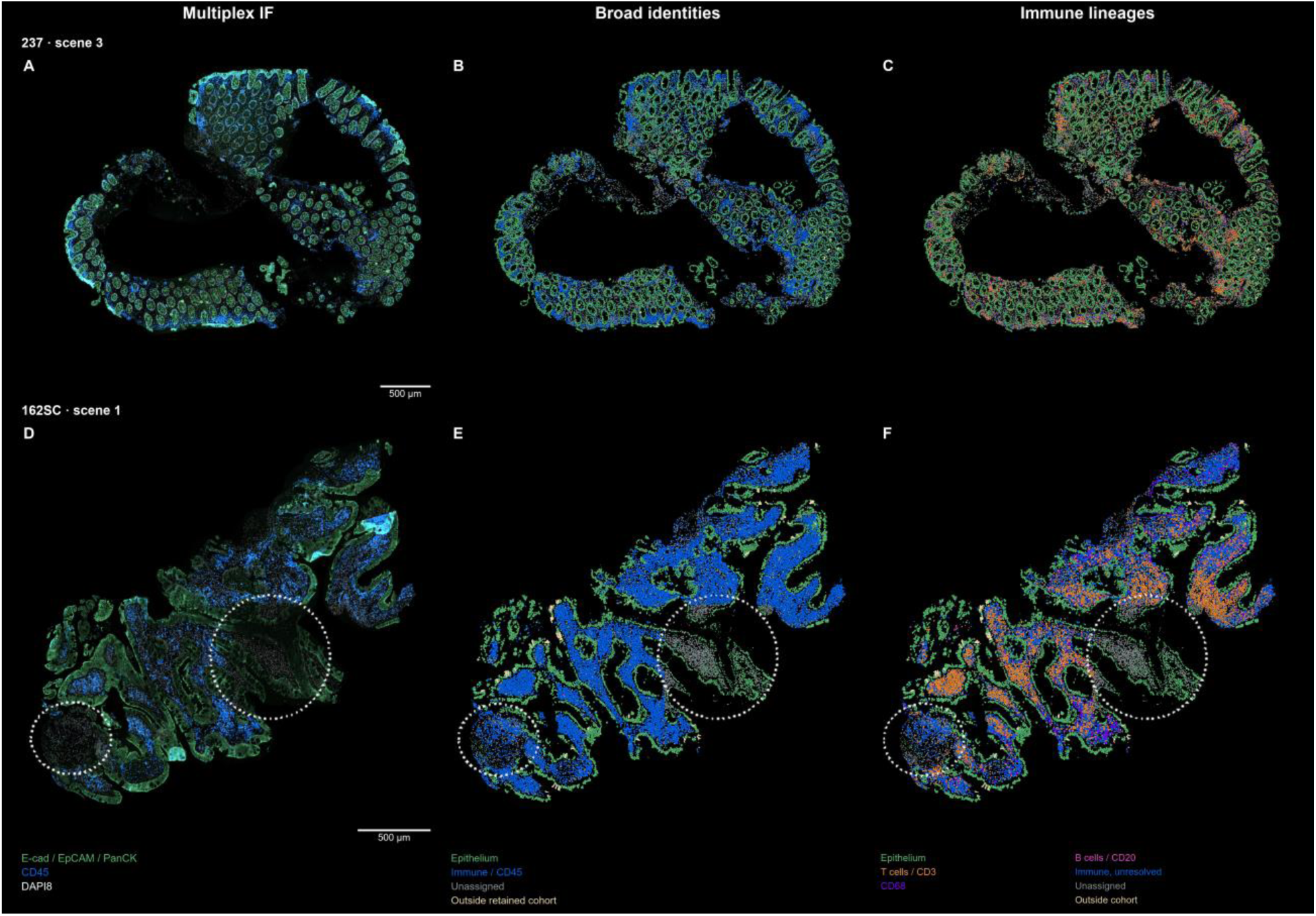
CytoTAILOR enables spatial mapping of cellular phenotypes in human IBD tissue. Representative multiplex immunofluorescence images and cytoTAILOR-derived cellular phenotypes from IBD tissue sections. **A**) Multiplex immunofluorescence staining of patient 237 showing epithelial markers (E-cadherin, EpCAM, and pan-cytokeratin; green) and CD45 (blue). **B**) Broad cellular classifications generated by cytoTAILOR, identifying epithelial (green), immune (blue), and unassigned (gray) populations. **C**) Spatial mapping of individual immune lineages, including T cells (orange), myeloid cells (purple), B cells (pink), other immune cells (blue), and unassigned cells (gray), with epithelial cells shown in green. **D–E**) Corresponding multiplex immunofluorescence images, broad cellular classifications, and immune lineage assignments for patient 162. Scale bars, 500 µm. White dotted circles represent areas that lack local phenotype assignment due to low marker signal (**D-F**).

cytoTAILOR selected different methods across the nine endpoints (**Fig 3**). Epithelium and CD45^+^ cell identity used targeted measurements with averaged logistic-regression and histogram-gradient-boosting probabilities. T cell identification combined features learned by an unsupervised VAE with targeted measurements in a logistic regression model. B cell identification paired engineered measurements with logistic regression, whereas CD68^+^ myeloid cell identification paired CNN-derived features with a logistic regression classifier. For CD4, CD8α, CD103 and FoxP3, the pipeline selected targeted measurements, using random forests for CD4 and CD8α and logistic regression for CD103 and FoxP3.

**Figure 3.**
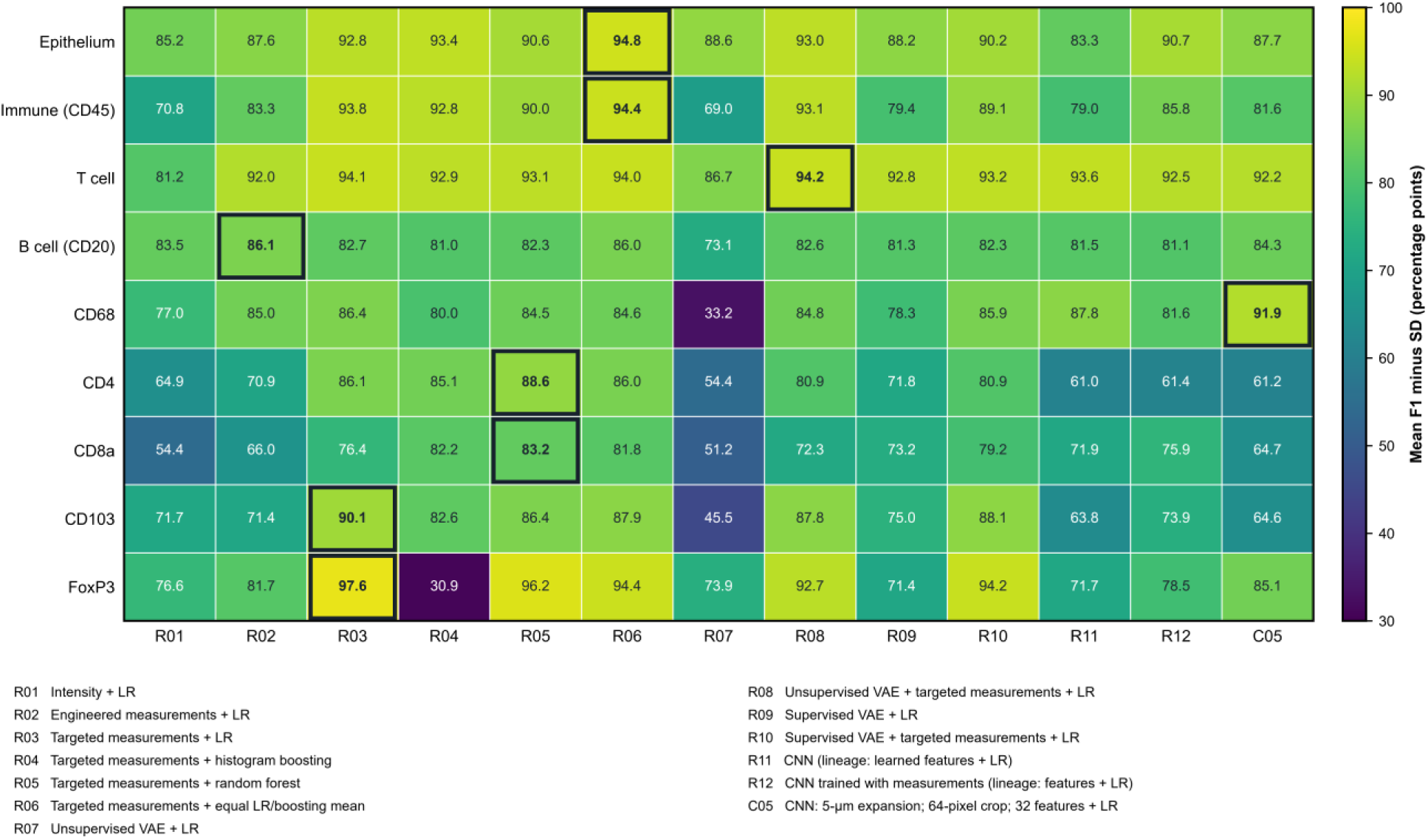
Summary of the 14-route comparison performed by cytoTAILOR for each expert-annotated cellular phenotype. Heatmap shows mean F1 scores - SD for each identified phenotype across the evaluated modules, indicated by “R0#” in the legend. Black boxes denote the optimized module selected for each cellular phenotype. Phenotypes are organized according to lineage hierarchy, such that classification requires expression of all defining lineage markers. For example, CD4^+^ cells must satisfy the hierarchical criterion CD45^+^CD3^+^CD4^+^.

CellSighter and Nimbus served as independent benchmarks. The same endpoint-specific recipes and cutoffs were used for performance evaluation and application to the matched tissue images. For each patient, model parameters were fitted using data from the other patients.

### 3.2 CytoTAILOR phenotyping performance relative to CellSighter and Nimbus

Across the nine primary endpoints, cytoTAILOR achieved a patient-mean F1 of 94.2 ± 1.7%, compared with 90.1 ± 0.4% for CellSighter and 87.5 ± 2.0% for Nimbus (**Fig. 4A**). Sensitivity was 94.1 ± 3.6%, 89.7 ± 1.3% and 85.6 ± 3.3%, respectively (**Fig. 4B**); specificity was 97.1 ± 1.4%, 95.2 ± 0.7% and 94.6 ± 2.8% (**Fig. 4C**). Precision was 94.8 ± 2.5% for cytoTAILOR, compared with 91.3 ± 0.9% and 92.1 ± 3.7% for CellSighter and Nimbus (**Fig. 4D**). Mean average precision was 98.3%, 94.6% and 95.7%, respectively (**Fig. 4E**), and mean ROC-AUC was 99.3%, 96.5% and 98.3% (**Fig. 4F**). Means and sample SDs summarize four patients, with equal weighting of the nine endpoints within each patient. F1 differences were significant in Holm-adjusted paired t tests (both adjusted p approximately 0.011); the shared-development design and small cohort limit final inferential interpretation.

**Figure 4.**
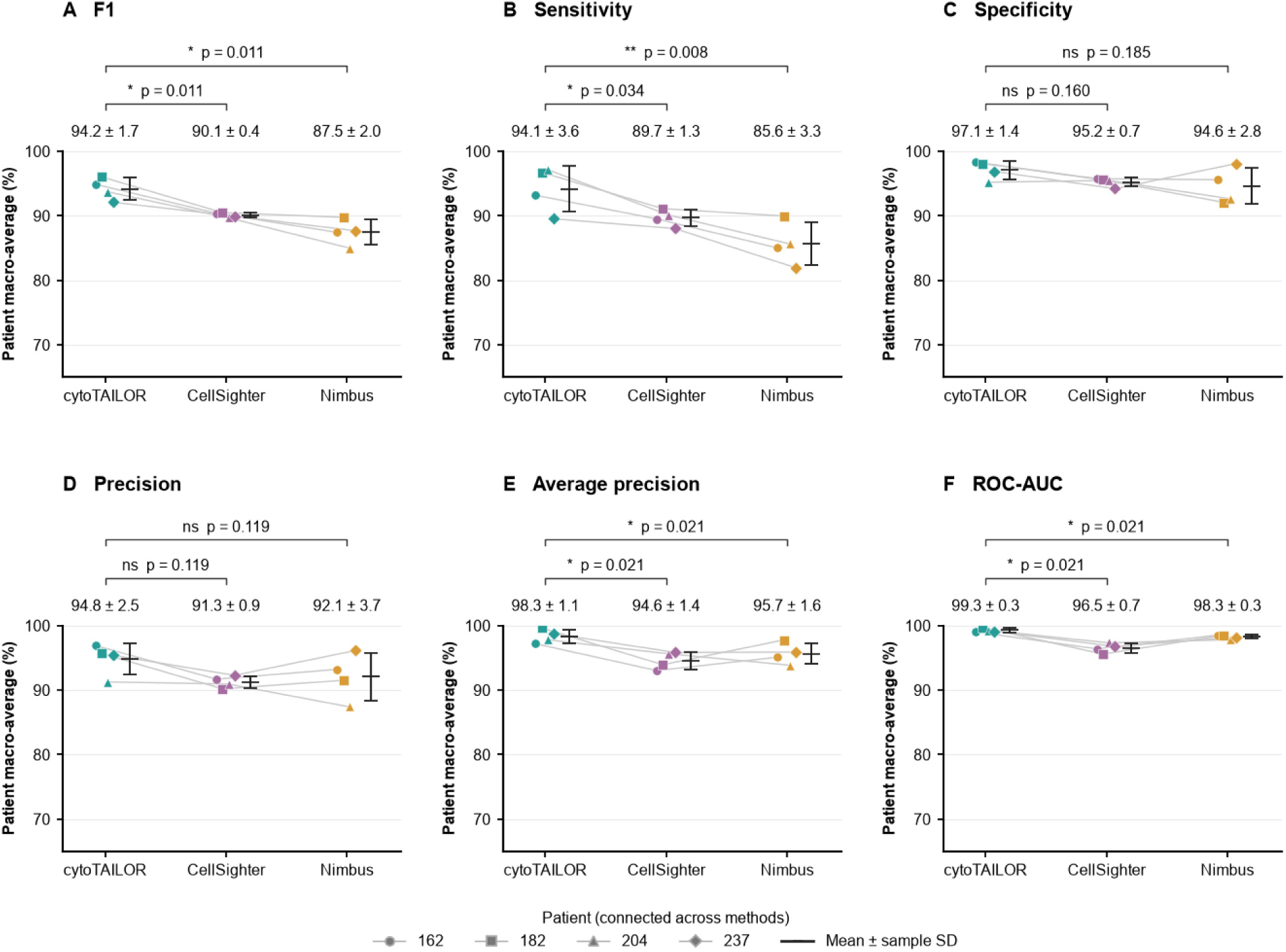
Comparative performance of cytoTAILOR, CellSighter, and Nimbus across patient samples. Performance was evaluated using **A**) F1 score, **B**) sensitivity, **C**) specificity, **D**) precision, **E**) average precision, and **F**) area under the receiver operating characteristic curve (ROC-AUC). All metrics are expressed as percentages and presented as macro-averages ± standard deviation across cellular phenotypes. Individual dots represent independent patient samples. Statistical significance is indicated as P < 0.05. Displayed level of significance reflects P-values post Holm-adjustment.

cytoTAILOR had the highest mean F1 score for six of the nine endpoints. Its mean F1 was 96.5% for epithelial, CD45^+^, and T cell identification, and 94.2% for B cell identification, and 94.9% for CD68^+^ myeloid cell identification. For individual marker classification, mean F1 scores were 89.3% for CD4, 88.2% for CD8α, 92.7% for CD103 and 98.9% for FoxP3. CellSighter had the highest mean F1 for B cells (98.7%) and CD8α (88.6%), and Nimbus had the highest mean F1 for CD4 (96.0%).

In the development cohort, cytoTAILOR achieved patient-mean precision of 94.8%, negative predictive value of 97.3%, average precision of 98.3% and AUROC of 99.3%. Mean prediction coverage across the evaluated endpoints was 99.97%. Pooled ROC and PR curves are provided in the supplement.

### 3.3 T-cell subtype discrimination and annotation learning curves

Among T cells explicitly annotated as negative for the marker being evaluated, patient-mean specificity across four patients was 96.9% for CD4, 94.6% for CD8α, 100.0% for CD103 and 97.6% for FoxP3. These estimates were based on 50, 49, 33 and 74 marker-negative cells, respectively. The CD103 classifier correctly classified 33 cells annotated as CD103^-^. Among 84 cells with complete annotations, exact agreement with the reference annotations for T cell identity and all three marker states (CD4/CD8α/CD103) was 77.4% with equal weighting across patients. Agreement was lower when the full T cell profile had to match than when markers were evaluated individually.

Increasing the fraction of available labels from 80% to 100% changed assessed F1 by less than 0.3 percentage points for CD45, epithelium, and T cell identity (0.21, 0.26, and 0.24). Larger gains were observed for CD8α (4.01 points), CD103 (2.68 points) and the FoxP3 classification within CD4^+^, CD8α^-^ T cells (4.24 points), although the magnitude of these gains varied substantially across patients. CD68 classification also improved on average, with substantial between-patient variation. Over this range, additional annotations yielded little improvement for broad cell identities and larger gains for several individual marker decisions.

The learning curves quantify the effect of annotation volume on training and calibration of classifiers that use features from an unsupervised VAE. They characterize conditional marker decisions within the tested range of annotation fractions, rather than the complete cytoTAILOR pipeline. No plateau was imposed, and additional curves for sensitivity, specificity, and specificity among marker-negative T cells are provided in the supplement.

### 3.4 Whole-tissue phenotyping and histological correspondence

cytoTAILOR, CellSighter, and Nimbus generated predictions for the same 618,548 eligible cells outside the validation set across 17 image fields from four patients. Cells were eligible if they had usable target segmentation masks and their model inputs fell outside reserved regions. Each method retained its previously selected configurations and thresholds throughout the tissue analyses.

Whole-tissue maps showed glandular epithelial structures and spatial distribution of immune populations alongside the corresponding IF signal (**Fig 2**). Comparison of candidate configurations in matched fields illustrated the effect of model choice on cell classifications as positive and their spatial distribution (**Fig 5**). Outlines indicating agreement with the reference annotations were shown only for expert-annotated cells. The remaining colored masks depict model predictions. These fields illustrate spatial differences among candidate configurations; matched benchmark performance is summarized in **Fig. 4**. Unannotated tissue predictions do not provide additional accuracy measurements.

**Figure 5.**
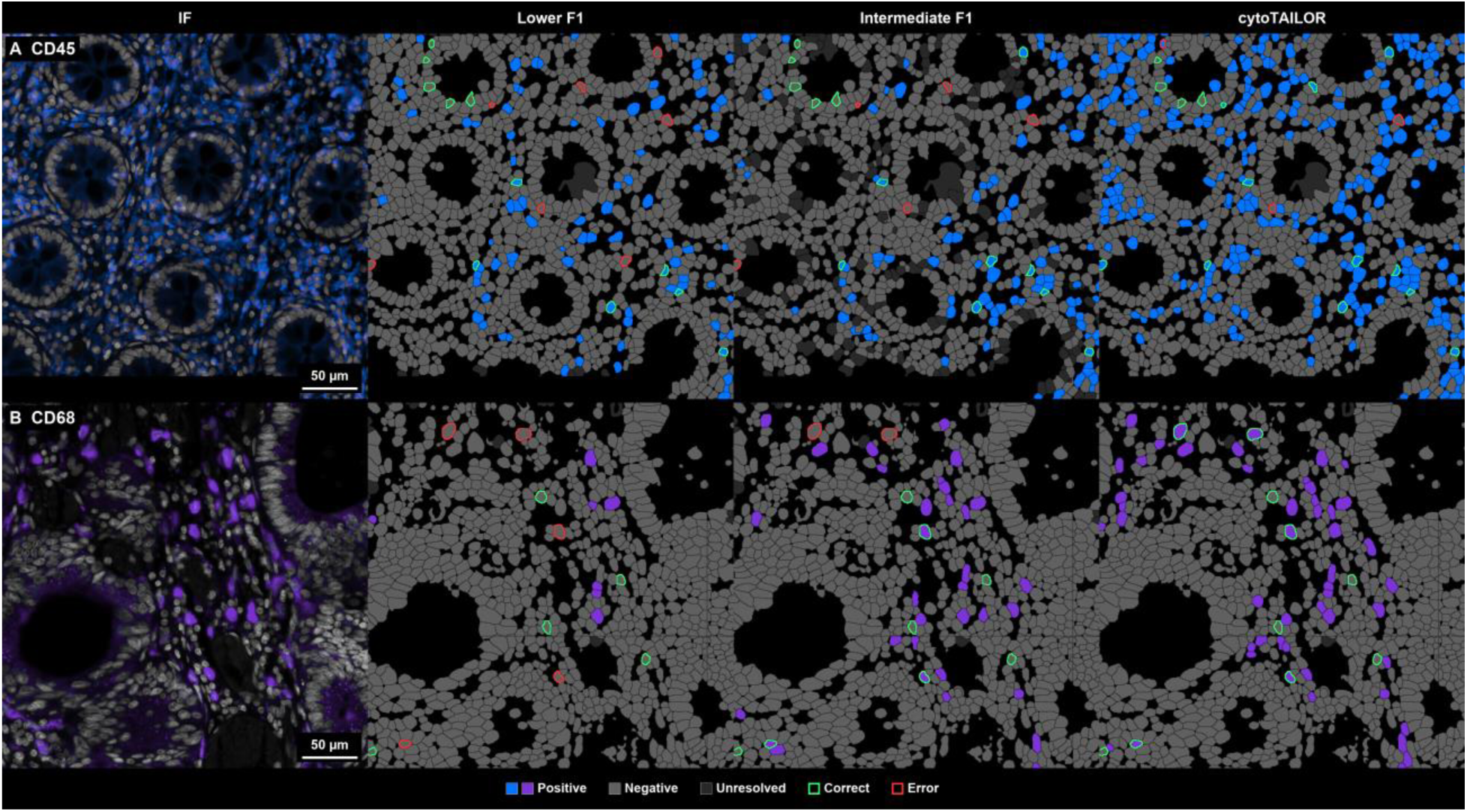
Comparison of cytoTAILOR classification performance across module selection strategies. Representative tissue images showing cellular classifications generated by individual cytoTAILOR modules representing lower-F1, intermediate, and optimized adaptive selection for (**A**) CD45 and (**B**) CD68. Ture positive cells are shown in blue (CD45) or purple (CD68), negative cells in light gray. Green outlines indicate cells correctly classified as positive or negative relative to expert annotations by the selected module, while red outlines indicate cells incorrectly classified either positive or negative by that module. Scale bars, 50 µm.

Registration of serial H&E and IF sections aligned the phenotype maps with histological regions delineated by a trained pathologist (**Fig 6**). Because individual cells may appear in only one of the serial sections, correspondence was assessed at the regional level. The mapped compartments provided a common basis for comparing predicted immune composition across the three methods.

**Figure 6.**
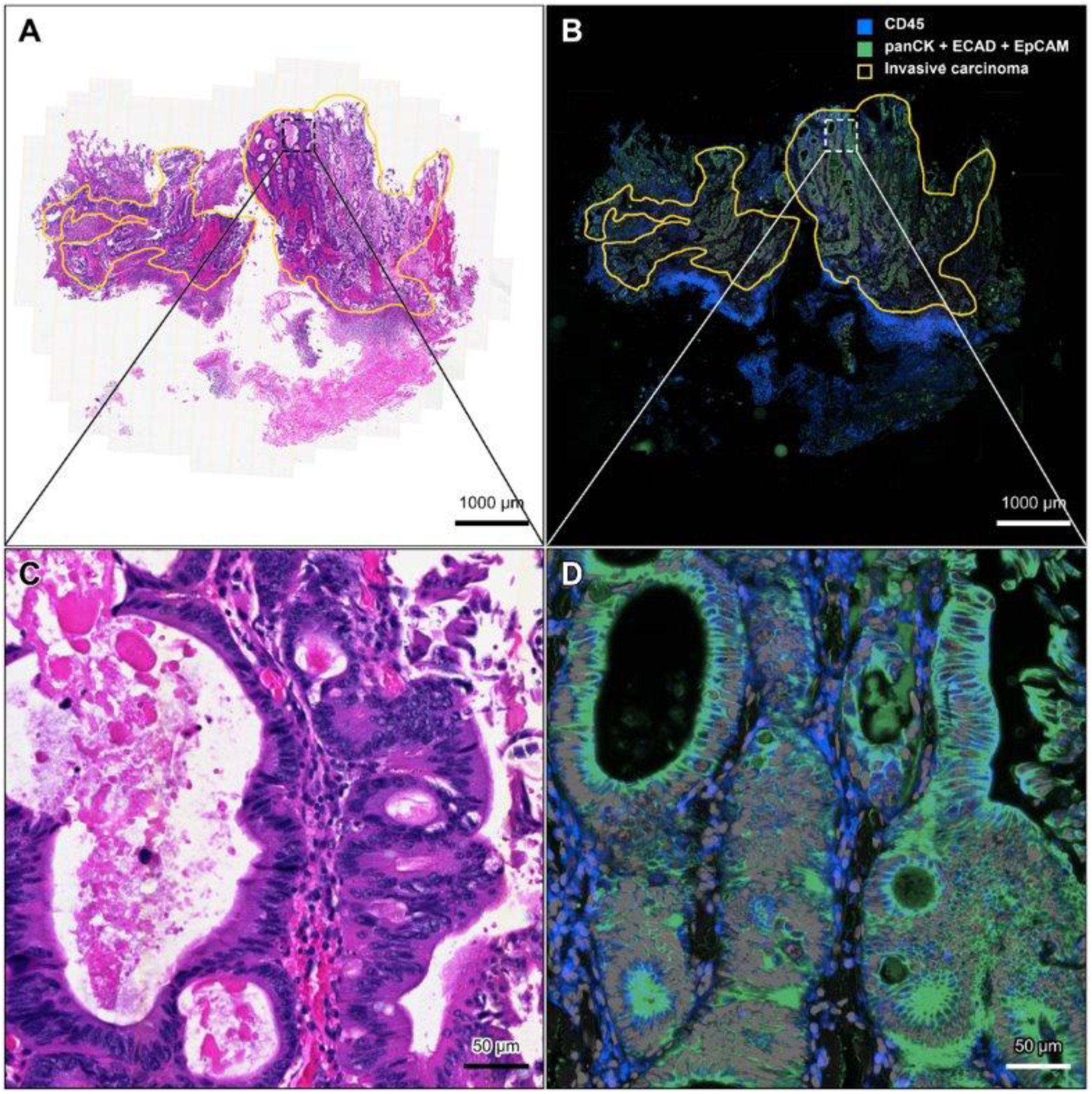
Validated cellular phenotypes resolve interpretable spatial microenvironments in colorectal tissue. **A**) H&E-stained serial section of invasive colorectal carcinoma with pathologist-annotated regions outlined in yellow. **B**) Corresponding multiplex IF image showing total epithelium (green) and CD45^+^ immune cells (blue), with pathologist annotations overlaid to demonstrate spatial correspondence between histopathological features and cellular phenotypes. **C–D**) Higher-magnification views of the corresponding regions of interest (ROIs), indicated by black boxes in (**A**) and (**B**), highlighting shared tissue features across serial sections. Scale bars: 1,000 µm (**A–B**); 50 µm (**C–D**).

### 3.5 Compartment-associated immune composition

Immune lineage composition varied across the histological compartments (**Fig. 7A**). Non-dysplastic mucosa and stroma were represented in four patients, whereas immune-rich regions, low-grade dysplasia, and carcinoma each had one contributing patient. In the patient with carcinoma, cytoTAILOR estimated CD68⁺ myeloid fractions of 13.8% in the carcinoma neighborhood and 13.2% in non-dysplastic mucosa. T cell profiles further distinguished these regions (**Fig. 7B**): CD103⁺ cells comprised 24.1% of T cells in carcinoma and 13.5% in non-dysplastic mucosa from the same patient. The direction of this difference was consistent across cytoTAILOR, CellSighter and Nimbus (**Fig. S6**). The FoxP3⁺CD4⁺CD8α⁻ fraction among all T cells in carcinoma varied across methods, whereas its enrichment within the CD4⁺CD8α⁻ parent population was directionally consistent.

**Figure 7.**
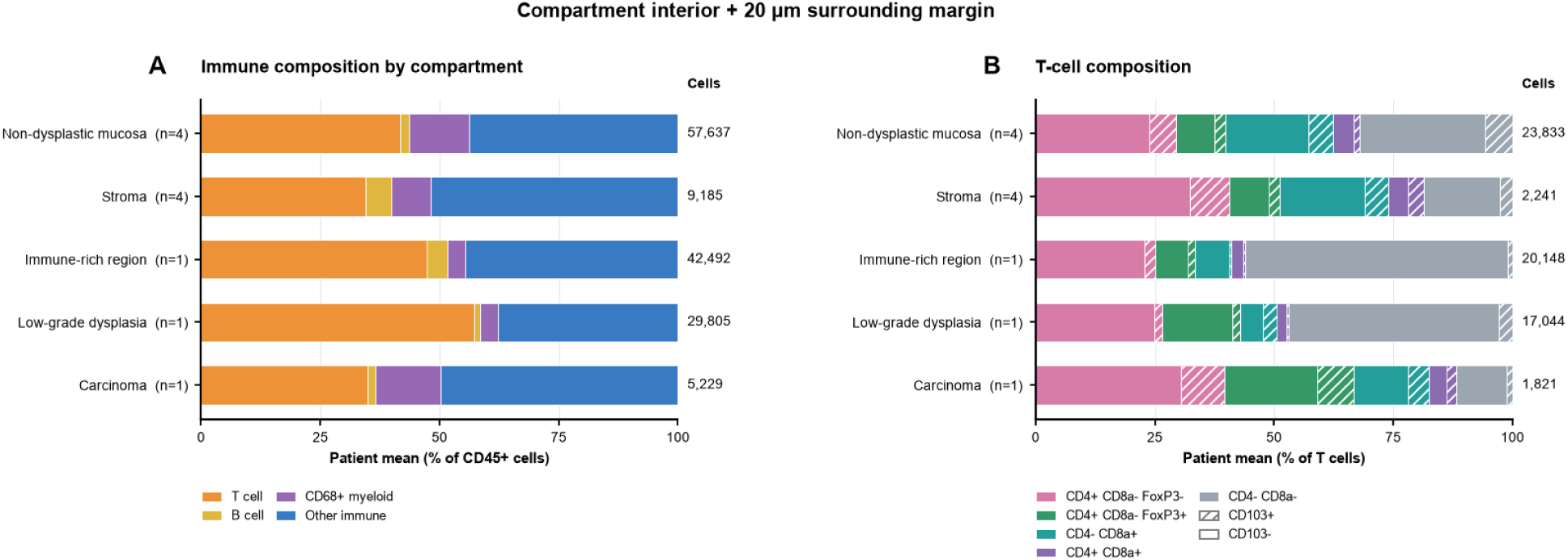
Application of cytoTAILOR to characterize the tissue microenvironment of IBD patient tissue. **A**) Immune-cell composition across pathologist-annotated ROIs, with T cells (orange), B cells (yellow), myeloid cells (purple), and other immune cells (blue). **B**) Further classification of T-cell subpopulations and assessment of their relative composition across pathologist-annotated ROIs. Helper T cells are shown in pink, regulatory T cells (Tregs) in green, cytotoxic T cells in teal, and co-positive T cells in purple. Outlined boxes indicate CD103^+^ T cells, while gray boxes represent all other CD45^+^CD3^+^ T cells.

Estimates varied across phenotyping methods for cell subsets defined by multiple marker calls, such as CD45^+^CD3^+^CD4^+^CD8α^-^FoxP3^+^ T cells. In carcinoma, this subset accounted for 27.1% of all T cells with cytoTAILOR, 39.1% with CellSighter and 6.6% with Nimbus. Using CD4^+^CD8α^-^ T cells as the denominator, all three methods showed a higher FoxP3^+^, all three methods showed a higher FoxP3^+^ fraction in carcinoma than in non-dysplastic mucosa from the same patient. Thus, the estimated abundance of this subset among all T cells varied by method, while the direction of the within-patient difference was consistent across all methods when assessed within the CD4^+^CD8α^-^ population. The relative abundance of T cells and CD68^+^ myeloid cells near the epithelium varied across patients and methods, with no consistent pattern of enrichment.

Comparisons involving carcinoma and low-grade dysplasia each drew on specimens from a single patient. These cross-sectional results identify descriptive spatial patterns for testing in larger cohorts and longitudinal studies of IBD-associated neoplasia.

## 4 Discussion

A central challenge in multiplexed immunofluorescence tissue imaging is translating signals from many protein markers into reliable cell identities. Within a single antibody panel, differences in staining intensity, background, and subcellular localization affect biomarker classification confidence, and a single incorrect biomarker call can change the assigned cell identity. cytoTAILOR addresses this challenge by using expert annotations to select features and classifiers for each biomarker before combining the resulting calls into biologically defined phenotypes and mapping those phenotypes to histological compartments. In the IBD biopsy development cohort, this approach achieved a patient-mean macro F1 score of 94.2% across nine phenotyping endpoints, higher than that of locally optimized CellSighter and Nimbus on the same cells. The principal contribution is a systematic way to adapt phenotyping to a specific dataset and then apply the selected configuration consistently across the tissue cohort.

The selected configurations illustrate the value of a biomarker-specific adaptation. Targeted measurements supported identification of epithelial and CD45^+^ cells and classification of several T-cell markers. T cell identification benefited from combining targeted measurements with features learned by a VAE, and CD68^+^ myeloid cell identification used features learned by a CNN. The selection criterion, mean F1 minus its between-patient standard deviation, favored configurations with both high average performance and low variability across patients. This annotation-informed selection of features and classifiers complements modular image-processing systems such as MCMICRO [20]. Differences in staining quality and spatial expression patterns motivate this flexibility, although the relative contributions of individual features and the extent to which signal-to-noise ratio influences method selection remain to be determined.

CellSighter and Nimbus provide two image-based approaches to phenotyping. CellSighter predicts cell identities from multichannel images, whereas Nimbus estimates positivity for individual markers [11, 12]. Both underwent study-specific training or optimization and were evaluated against cytoTAILOR using the same cells, reference labels, and phenotyping endpoints. cytoTAILOR achieved the highest average F1 across the nine endpoints and led on six. CellSighter had the highest F1 for B cells and CD8α, and Nimbus had the highest F1 for CD4. These differences underscore the effectiveness of evaluating methods for each phenotype of interest. Although model weights were fitted with each assessed patient held out, configurations and thresholds were selected using the development cohort. The reported performance therefore quantifies performance after project-specific optimization rather than independent validation, consistent with the intended use of cytoTAILOR for phenotyping within a defined imaging study.

The immune phenotyping results also showed why the choice of reference population is important for quantification accuracy. Specificity can be high when many negative cells belong to unrelated lineages, whereas marker-negative T cell specificity directly tests discrimination within the relevant parent population. Estimating specificity among marker-negative T cells tests the more focused question of whether the classifier can distinguish biomarker states within the relevant lineage. Exact agreement was lower for complete T-cell profiles, which require several correct calls on the same cell, then for individual biomarker. Sensitivity, precision, specificity, ranking metrics and prediction coverage therefore capture complementary aspects of the phenotyping performance [19]. The VAE learning curves further suggest where additional annotation may be most valuable. Broad cell identities showed limited improvement, while several finer biomarker decisions continued to improve. These curves characterize the VAE readout experiment and should not be interpreted as proof that the annotation set was sufficient for every final model.

Registering the phenotype maps to serial H&E-sections linked protein-defined cell populations to histologically defined compartments, while cyCIF identified protein-defined cell populations within and around those regions. All three phenotyping methods estimated the increased CD103^+^ T cell fraction in the carcinoma neighborhood relative to the non-dysplastic mucosa from the same patient was directionally consistent. CD103 is part of the αEβ7 integrin that can mediate adhesion to epithelial E-cadherin [21], making its spatial distribution a relevant observation in an epithelial tissue. Nevertheless, CD103 positivity alone does not establish tissue residency, cytotoxic function, or a causal role in carcinoma. Similarly, CD68^+^ identifies a myeloid biomarker-defined population without resolving macrophage functional states. These analyses provide localized biological hypotheses for larger IBD cohorts to test whether CD103^+^ T cells are preferentially associated with carcinoma across patients.

Comparing tissue maps across methods also revealed how the choice of parent population shapes biological interpretation. In carcinoma, the estimated fraction of all T cells classified as CD4^+^CD8α^-^FoxP3^+^ varied substantially across all methods. Within the CD4^+^CD8α^-^e T-cell population, all three methods estimated a higher FoxP3^+^ fraction in carcinoma than in non-dysplastic mucosa from the same patient. This does not establish which method is biologically correct in unannotated tissue, but it identifies the CD4/CD8α parent assignment as an important source of variation. FoxP3^+^ CD4 populations in colorectal cancer can include functionally distinct subsets [22]; the present marker panel therefore supports a FoxP3^+^ phenotype description without independently establishing suppressive regulatory function.

The main constraints are the small number of patients, incomplete annotation of some biomarker combinations and uneven representation of pathological compartments. Low-grade dysplasia and carcinoma were each available from only one patient, precluding a replicated comparison of those disease states. The 20-µm compartment margin increased the available cellular context but also included adjacent tissue, and expanded neighborhoods could overlap. Serial-section alignment supplies regional correspondence rather than one-to-one cellular matching. Finally, segmentation, signal assignment and expert labeling uncertainty remain potential sources of error, and some biological contrasts changed with the phenotyping method. These limitations define the scope of the current application: a demonstrated project-specific phenotyping workflow and exploratory characterization of the accompanying IBD tissue microenvironment.

## 5 Conclusion

cytoTAILOR combines optical preprocessing, expert annotations, and data-driven selection of biomarker-specific phenotyping configurations. In the IBD biopsy development cohort, cytoTAILOR achieved higher aggregate phenotyping performance than top-preforming pipelines. By linking biomarker-specific phenotyping to tissue architecture, the workflow provides an adaptable approach for studying how the composition and spatial organization of immune populations vary across histological states, from inflammation to dysplasia and carcinoma in IBD, with potential applications to other tissues and disease settings.

## Declarations

### Funding and acknowledgments

We would like to thank the Advanced Light Microscopy Core (ALMC RRID:SCR_009961) and Advanced Computing Center (ACC RRID:SCR_009959) at Oregon Health & Science University (OHSU). This research was supported by the National Institutes of Health/National Cancer Institute: P30CA069533 (MHW), R01CA260196 (SLG, MHW), R01CA253860 (SLG, MHW), T32CA254888 and 2T32CA254888-06A1 (TE); and the Kuni Foundation ACEBD0411 (SLG, MHW).

### Data and code availability

All data and analysis code are available upon request from the corresponding author.

### Author contributions

CCR: Formulation of research question and approach; data analysis and software design; manuscript drafting and revision.

TJE: Cyclic IF data acquisition; formulation of research question and approach; data analysis and annotation; manuscript drafting and revision.

JJ: Antibody selection, conjugation, purification and tissue staining.

CMY: Pathologist annotations of H&E images; manuscript drafting and revision.

ET: Pathologist annotation of H&E images; manuscript drafting and revision.

MT: Acquisition of pinch tissue biopsies; formulation of research question and approach; manuscript drafting and revision;

GB: Formulation of research question and approach; manuscript drafting and revision.

SG: Formulation of research question and approach; manuscript drafting and revision.

MW: Formulation of research question and approach; manuscript drafting and revision.

## Supporting information

Supplemental Methods and Results

