## Supplemental Methods and Results for "cytoTAILOR for annotation-informed phenotyping of cyclic immunofluorescence images in Inflammatory Bowel Disease biopsies"


#### Supplementary Methods

##### SM1: Study population and analytical scope

The study included seven biopsy specimens from four patients and 17 fluorescence image scenes. The matched development set contained 2,886 cells within a 4,586-cell development pool. The number of known positive and negative observations differed by endpoint because cells were not assigned a negative label when a marker had not been assessed. All specimens from the same patient were grouped together for fitting and assessment. **Table S3** provides scene coverage and endpoint-specific annotation support.

Here, cytoTAILOR denotes the current shared-development, internal-method pipeline. CellSighter and Nimbus were separate comparators and were not eligible for selection within cytoTAILOR. One route and one operating cutoff were selected per endpoint using cross-fitted predictions from all four development patients. The weights producing a patient’s development predictions were fitted without that patient, but that patient’s predictions and labels contributed to the shared configuration and cutoff selection. These results therefore characterize project-specific development performance rather than independent validation of a globally selected recipe.

The application described in this manuscript includes 618,548 technically eligible cells across all 17 scenes. An additional 1,577 cells were excluded because the 128-pixel context crops did not contain the required cells mask(s). The same eligible cell identities were used for the three-method biological comparison, seen in **Fig. S6** and **S7**.

##### SM2: Image registration and intensity preprocessing

The imaging acquisition comprised eight rounds with a nuclear acquisition in each round retained at the same channel index per file. Antibody-bearing rounds were 1, 2, 4, 5 and 6. Rounds 0, 3 and 7 contained background-designated non-nuclear channels. Table S1 lists the recorded marker and spectral-channel assignments, and background signal acquisitions are noted with “BG”. The labels 750, 647, 555 and 488 refer to the spectral channel the corresponding markers were imaged within. **Table S2** lists the antibody clones, vendors, catalogue numbers and final staining concentrations used in this study.

Fluorescence tiles and cycles were stitched and registered with ASHLAR using the repeated DAPI channel [1]. Estimated transforms placed the associated antibody channels in a shared coordinate system. This registration of repeated images of one section was separate from registration of the adjacent H&E section. The pixel size for all images was approximately 0.32524 µm per pixel.

Background subtraction accounted for exposure time. Channel-wise exposure times are detailed in **Table S4**. A detector offset of 100 digital numbers was subtracted from each background image, and the remaining intensity was multiplied by the ratio of marker exposure to background exposure. Corrected values were clipped to the unsigned 16-bit range. DAPI was retained without this pixel-wise background-channel subtraction.

Normalization was done cohort-wide by windowing each image into a shared dynamic range. This was done by isolating the cell with a mean intensity at the $99^{th}$ percentile across all samples, sampling at most 50,000 cells per tissue unit. High cell-intensity variability outliers were excluded before estimating the range. Cells with mean intensities below the $10^{th}$ percentile across all tissue sections informed the black anchors; the high-intensity isolated cell’s 99.5th-percentile then informed the white anchors. Black and white anchors used per channel can be seen in **Table S4**. Each tissue section was then stretched to the range dictated by the black and white anchors, where any values above or below that range were clipped. The pixels were then converted to a range of 0-1, followed by multiplication by 65,535 and transformed back into a uint16 datatype prior to saving in the OME-Zarr image format. The goal of this normalization was to isolate the biologically meaningful portion of the signal cohort-wide, stretch that to the entire dynamic range allowed by a 16-bit data type, while preserving variation in intensity across the cohort due to true biological variation.

#### SM3 Candidate models and the final route catalogue

The final modular comparison comprised 49 routes: 12 measurement, VAE and CNN routes and 37 additional stored generic CNN configurations. The added configurations corresponded to 75 stage-specific models. They varied the crop size, representation dimension, measurement region, channel panel, windowing or measured feature concatenation. The CNN backbone was held at three convolutional blocks. Eligibility differed by stage because not every configuration had been fitted for every endpoint. **Tables S5** and **S6** identify available stages.

The measurement routes used logistic regression, histogram gradient boosting, random forest, or an equal arithmetic average of logistic-regression and boosting probabilities. R01 and R02 used logistic regression with $C = 0.01$. Targeted logistic regression used $C = 0.01$, the lbfgs solver and a maximum of 5,000 iterations. Targeted boosting used 150 iterations, learning rate 0.05, maximum depth 3, seven leaves, minimum leaf size 20, L2 regularization 10 and no internal early stopping. Targeted random forest used 250 trees, maximum depth 8 and minimum leaf size

5. Missing values were median imputed from training data; scaling was fitted on training data for the applicable classifiers. Patient/class weighting limited dominance by patients with more annotations.

The generic image encoder used three stride-2 convolutional blocks with 24, 48 and 64 channels, group normalization and SiLU activations. A pooled image representation and target-weighted pooled features fed a 128-unit layer and the selected bottleneck dimension. The unsupervised VAE variants utilized the MORPHAEUS architecture [2], where its unsupervised representation was learned from images rather than phenotype labels. Phenotype labels trained the downstream readout. Supervised VAE and CNN variants incorporated phenotype supervision during representation learning. Image-only and image-plus-measurement variants were separate candidates.

The saved generic training implementation used AdamW with learning rate 0.0003, weight decay 0.0001 and gradient clipping at 5. Quarter-turn rotations and flips augmented training images. Training-only stopping splits and early stopping determined the fitting duration, followed by a fitting on the corresponding training partition. The standard VAE and CNN configurations allowed up to 400 and 200 epochs, respectively, with a minimum of 40.

For the final optimized IBD pinch biopsy cycIF pipeline, R06 assigned CD45 and epithelial identity, R08 assigned T-cell lineage, R02 assigned B-cell lineage, C05 assigned $CD68^{+}$ myeloid identity, R05 assigned CD4 and CD8a, and R03 assigned CD103 and FoxP3. C05 used a 5-μm nuclear expansion, a 64-pixel crop and a 32-dimensional CNN representation. Its lineage prediction used a logistic readout of learned features. The selected routes and exact cutoffs appear in **Table S7** with final F1 scores for each phenotypic end point detailed in **Table S8**.

### Supplementary Tables

#### Table S1: Imaging rounds & details

| Round | DAPI | AF488 | AF555 | AF647 | AF750 |
| --- | --- | --- | --- | --- | --- |
| **0** | DAPI0 | BG | BG | BG | BG |
| **1** | DAPI1 | ECAD | PD1 | CD68 | BG |
| **2** | DAPI2 | CD20 | CD45 | CD8a | panCK |
| **3** | DAPI3 | BG | BG | BG | BG |
| **4** | DAPI4 | EpCAM | CD4 | BG | BG |
| **5** | DAPI5 | BG | BG | CD3 | FoxP3 |
| **6** | DAPI6 | BG | CD103 | BG | BG |
| **7** | DAPI7 | BG | BG | BG | BG |

Marker assignments are shown by imaging round and fluorescence channel. DAPI was acquired in each round; BG denotes a background-designated acquisition.

**Table S2: Antibody information**

| Antibody Target | Clone | Catalog # | Company | Host | Dilution |
| --- | --- | --- | --- | --- | --- |
| **AffiniPure Donkey anti-Mouse** | N/A | 715-005-150 | Jackson ImmunoResearch | Dk | 350 nM |
| **CD103** | EPR4166 | ab271889 | Abcam | Rb | 15 |
| **CD20** | 250306 | NBP2-80486 | Bio-techne | Ms | 20 |
| **CD3** | SP7 | ab205228 | Abcam | Rb | 15 |
| **CD4** | EPR6855 | ab181724 | Abcam | Rb | 20 |
| **CD8a** | C8144B | MA5-13473 | Thermofisher | Ms | 20 |
| **CD68** | 815CU17 | 14-0687-82 | Fisher Scientific | Ms | 5 |
| **CD45** | RM1007 | ab282847 | Abcam | Rb | 15 |
| **FoxP3** | 236A/E7 | 14/4777/82 | Invitrogen | Ms | 20 |
| **E-cadherin** | EP700Y | ab201499 | Abcam | Rb | 15 |
| **EpCAM** | VU-1D9 | ab212579 | Abcam | Ms | 20 |
| **pan-cytokeratin** | AE1/AE3 | sc-81714 | SCBT | Ms | 15 |

Reagent targets, clones, catalogue numbers, suppliers, host species and working concentrations are listed. Concentrations are expressed in µg/mL unless otherwise indicated. Dk, donkey; Rb, rabbit; Ms, mouse; N/A, not applicable.

**Table S3: Final label quantities**

| Endpoint | Patient 162 | Patient 182 | Patient 204 | Patient 237 | Total |
|---|---|---|---|---|---|
| **Epithelium** | 569 / 458 | 229 / 286 | 431 / 290 | 237 / 308 | 1466 / 1342 |
| **Immune (CD45)** | 410 / 616 | 269 / 245 | 258 / 463 | 278 / 267 | 1215 / 1591 |
| **T cell** | 189 / 659 | 125 / 302 | 141 / 507 | 197 / 299 | 652 / 1767 |
| **B cell (CD20)** | 22 / 827 | 44 / 383 | 24 / 624 | 17 / 481 | 107 / 2315 |
| **CD68 myeloid** | 19 / 831 | 11 / 418 | 19 / 629 | 14 / 483 | 63 / 2361 |
| **CD4** | 35 / 66 | 13 / 35 | 30 / 41 | 36 / 42 | 114 / 184 |
| **CD8a** | 28 / 74 | 19 / 27 | 19 / 44 | 20 / 40 | 86 / 185 |
| **CD103** | 31 / 60 | 15 / 29 | 12 / 45 | 23 / 35 | 81 / 169 |
| **FoxP3** | 36 / 80 | 8 / 38 | 12 / 43 | 17 / 49 | 73 / 210 |

Values indicate positive / negative annotated cells for each endpoint across the four development patients. Totals sum the patient-specific counts.

**Table S4: Imaging exposure times & normalization anchors**

| Marker | Reference exposure (ms) | Black anchor | White anchor |
| --- | ---: | ---: | ---: |
| **CD103** | 450 | 110.367 | 500.783 |
| **CD20** | 500 | 311.314 | 1710.545 |
| **CD3** | 300 | 412.678 | 4288.584 |
| **CD4** | 500 | 1461.448 | 8045.912 |
| **CD45** | 300 | 6868.749 | 33955.986 |
| **CD68** | 450 | 1574.617 | 9473.53 |
| **CD8a** | 300 | 161.152 | 3772.749 |
| **Ecad** | 100 | 350.658 | 6420.799 |
| **EpCAM** | 650 | 247.843 | 1452.881 |
| **FoxP3** | 650 | 216.807 | 1661.661 |
| **PanCK** | 100 | 366.089 | 20504.592 |

Reference exposure times and frozen black and white anchors define the cohort-wide linear intensity transformation. Anchors are expressed as background-corrected digital numbers at the corresponding reference exposure.

**Table S5: Base pipeline configurations**

| Route | Representation and classifier |
| --- | --- |
| **R01** | Intensity + LR |
| **R02** | Engineered measurements + LR |
| **R03** | Targeted panels + LR |
| **R04** | Targeted panels + HGB |
| **R05** | Targeted panels + RF |
| **R06** | Targeted panels + LR/HGB mean |
| **R07** | Unsupervised VAE + LR |
| **R08** | Unsupervised VAE + targeted measurements + LR |
| **R09** | Supervised VAE + LR |
| **R10** | Supervised VAE + targeted measurements + LR |
| **R11** | CNN |
| **R12** | CNN + measurements |

Routes combine intensity measurements, engineered or targeted features, and learned representations with classification methods. LR, logistic regression; HGB, histogram gradient boosting; RF, random forest; VAE, variational autoencoder; CNN, convolutional neural network. R06 averages LR and HGB probabilities with equal weights.

**Table S6: Expanded CNN variants**

| Route | Model | Region | Crop / dim |
| --- | --- | --- | --- |
| **C01** | CNN | cellpose_sam | 64 / 32 |
| **C02-05** | CNN | expand_(1-5) um | 64 / 32 |
| **C06** | CNN | nuclear | 64 / 32 |
| **C07** | CNN | watershed_2um | 64 / 32 |
| **C08** | CNN | watershed_5um | 64 / 32 |
| **C09** | CNN+measured | cellpose_sam | 64 / 32 |
| **C10-22** | CNN+measured | expand_1um | (36, 64, 128) / (8, 16, 32, 64, 128) |
| **C23-25** | CNN+measured | expand_(2-5) um | (36, 64. 128) / (8, 16, 32, 64, 128) |
| **C26-35** | CNN+measured | nuclear | 36 / 32 |
| **C36** | CNN+measured | watershed_2um | 64 / 32 |
| **C37** | CNN+measured | watershed_5um | 64 / 32 |

Variants combine CNN representations, with or without measured features, with different target masks, crop sizes and representation dimensions. Crop / dim denotes square crop width in pixels and representation dimensionality, respectively. Expansion and watershed distances are expressed in micrometers. Rows C10-22, C23-25 and C36-36 are condensed with the specific parameter variations tested noted in parentheses.

**Table S7: Final routes, representations, classifiers and corresponding cutoff values**

| Endpoint | Route | Selected representation and classifier | Cutoff |
| --- | --- | --- | --- |
| **Epithelium** | R06 | Targeted measurements; LR/boosting mean | 0.500168 |
| **CD45** | R06 | Targeted measurements; LR/boosting mean | 0.567529 |
| **T cell** | R08 | Unsupervised VAE + targeted measurements; LR | 0.502365 |
| **B cell** | R02 | Engineered measurements; LR | 0.655836 |
| **CD68** | C05 | CNN, 5-µm expansion, 64-pixel crop, 32 dimensions; lineage LR | 0.583220 |
| **CD4** | R05 | Targeted measurements; random forest | 0.570808 |
| **CD8a** | R05 | Targeted measurements; random forest | 0.604321 |
| **CD103** | R03 | Targeted measurements; LR | 0.499733 |
| **FoxP3** | R03 | Targeted measurements; LR | 0.466168 |

The detailed configurations were selected using patient-mean F1 minus between-patient SD. Selected representations, classifiers and score cutoffs are listed for each endpoint; route definitions are provided in Tables S5 and S6.

**Table S8: Final F1 scores**

| Endpoint | cytoTAILOR | CellSighter | Nimbus |
| --- | --- | --- | --- |
| Epithelium | 96.5 ± 1.6 | 94.4 ± 3.8 | 92.1 ± 3.9 |
| CD45 | 96.5 ± 2.1 | 94.9 ± 2.6 | 87.8 ± 3.8 |
| T cell | 96.5 ± 2.3 | 93.9 ± 3.4 | 90.3 ± 5.5 |
| B cell | 94.2 ± 7.8 | 98.7 ± 1.6 | 78.6 ± 5.7 |
| CD68 | 94.9 ± 3.0 | 92.3 ± 7.4 | 83.0 ± 5.3 |
| CD4 | 89.3 ± 0.7 | 85.7 ± 5.6 | 96.0 ± 2.4 |
| CD8a | 88.2 ± 5.0 | 88.6 ± 2.2 | 70.0 ± 5.4 |
| CD103 | 92.7 ± 2.6 | 76.2 ± 4.5 | 91.9 ± 2.6 |
| FoxP3 | 98.9 ± 1.4 | 86.5 ± 6.1 | 97.6 ± 1.7 |

Values are percentages reported as mean ± sample SD across four development patients using matched annotated cells.

### Supplementary Figures

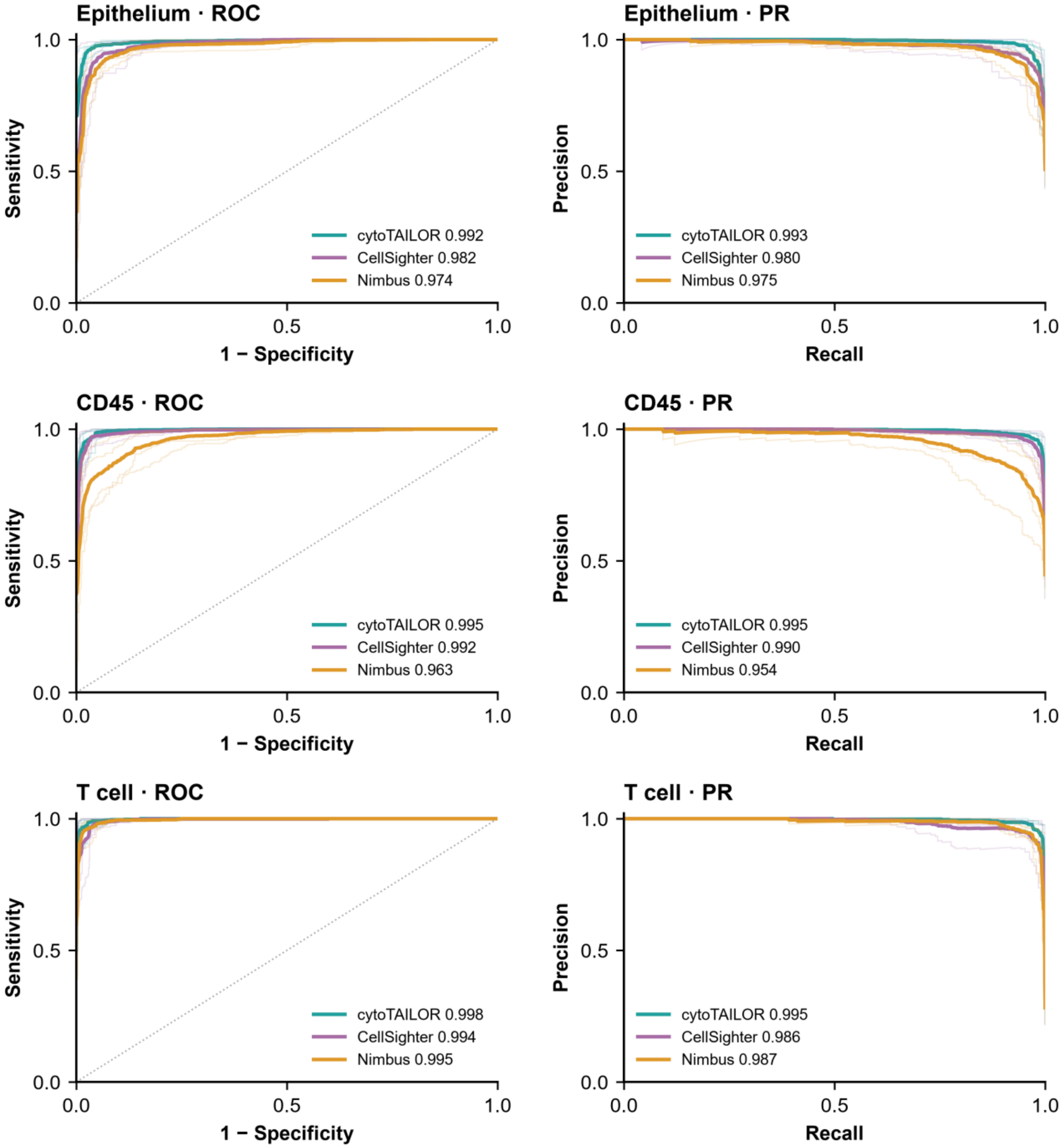


**Figure S1. ROC and precision–recall curves for epithelial, CD45-positive immune and T-cell classification.** Shared-development comparisons include cytoTAILOR, tuned CellSighter and tuned Nimbus evaluated on matched annotated cells from four patients. Faint lines show individual patients; thick lines show equally weighted patient-average curves. Legend values indicate mean patient ROC-AUC (left) or average precision (right). Dotted diagonals indicate chance discrimination.

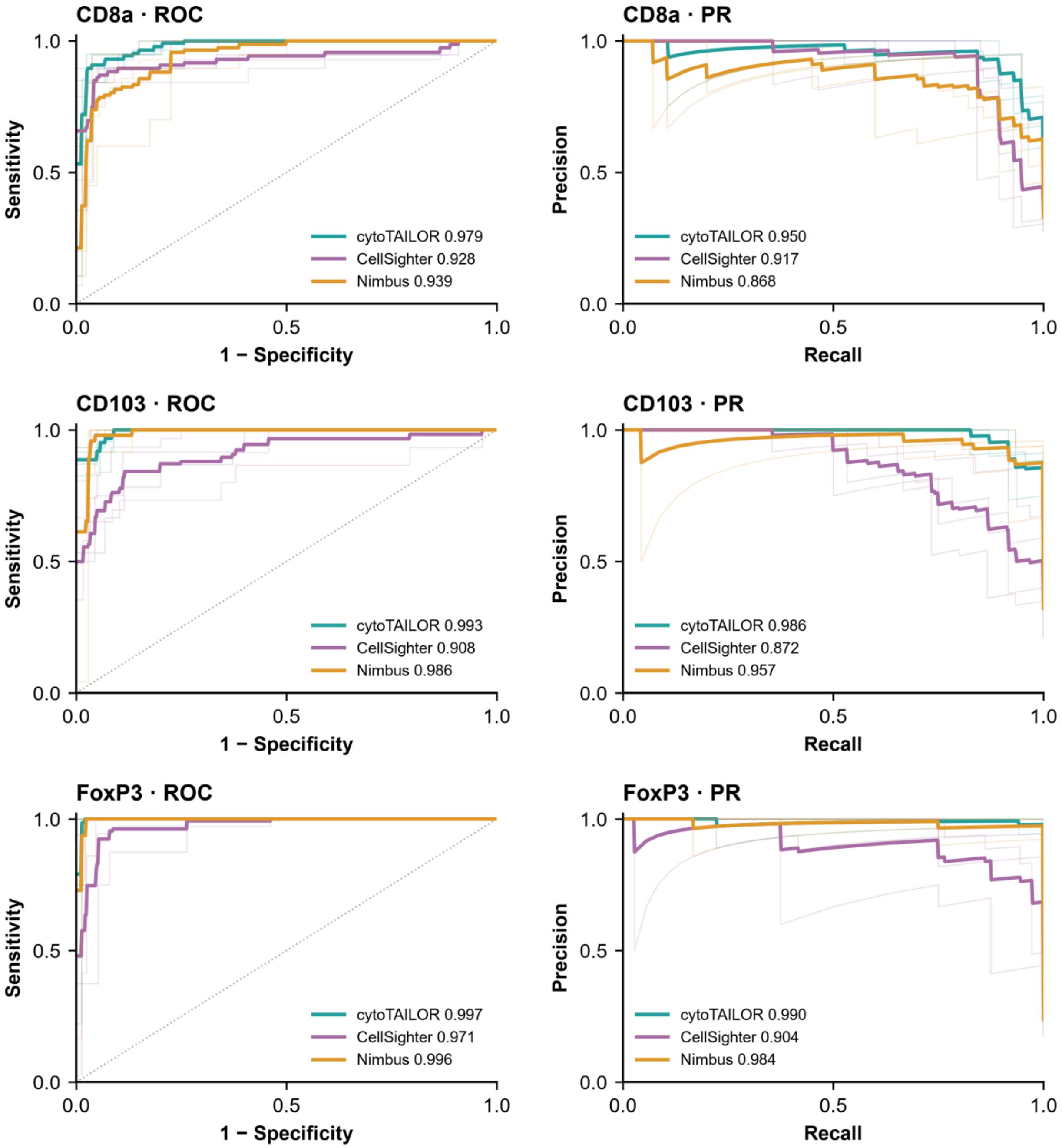



**Figure S2. ROC and precision–recall curves for CD8α, CD103 and FoxP3 classification.** Curves compare cytoTAILOR, tuned CellSighter and tuned Nimbus on matched annotated cells. Faint lines show individual patients and thick lines show patient-average curves. Legend values indicate mean patient ROC-AUC (left) or average precision (right); averaging and comparison settings follow Figure S1.

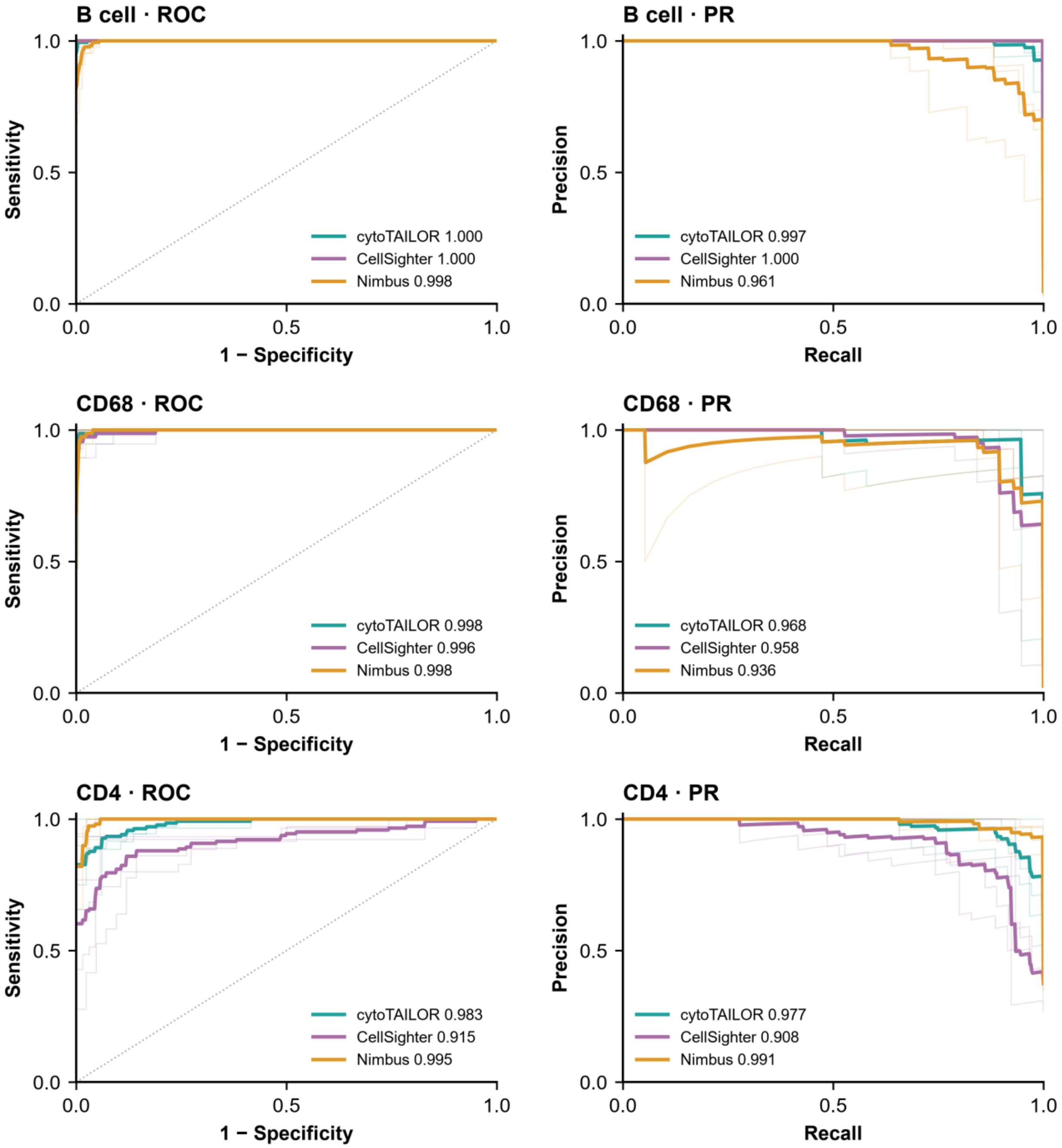


**Figure S3. ROC and precision–recall curves for B-cell, CD68-positive myeloid and CD4 classification.** Curves compare cytoTAILOR, tuned CellSighter and tuned Nimbus on matched annotated cells. Faint lines show individual patients and thick lines show patient-average curves. Legend values indicate mean patient ROC-AUC (left) or average precision (right); averaging and comparison settings follow Figure S1.

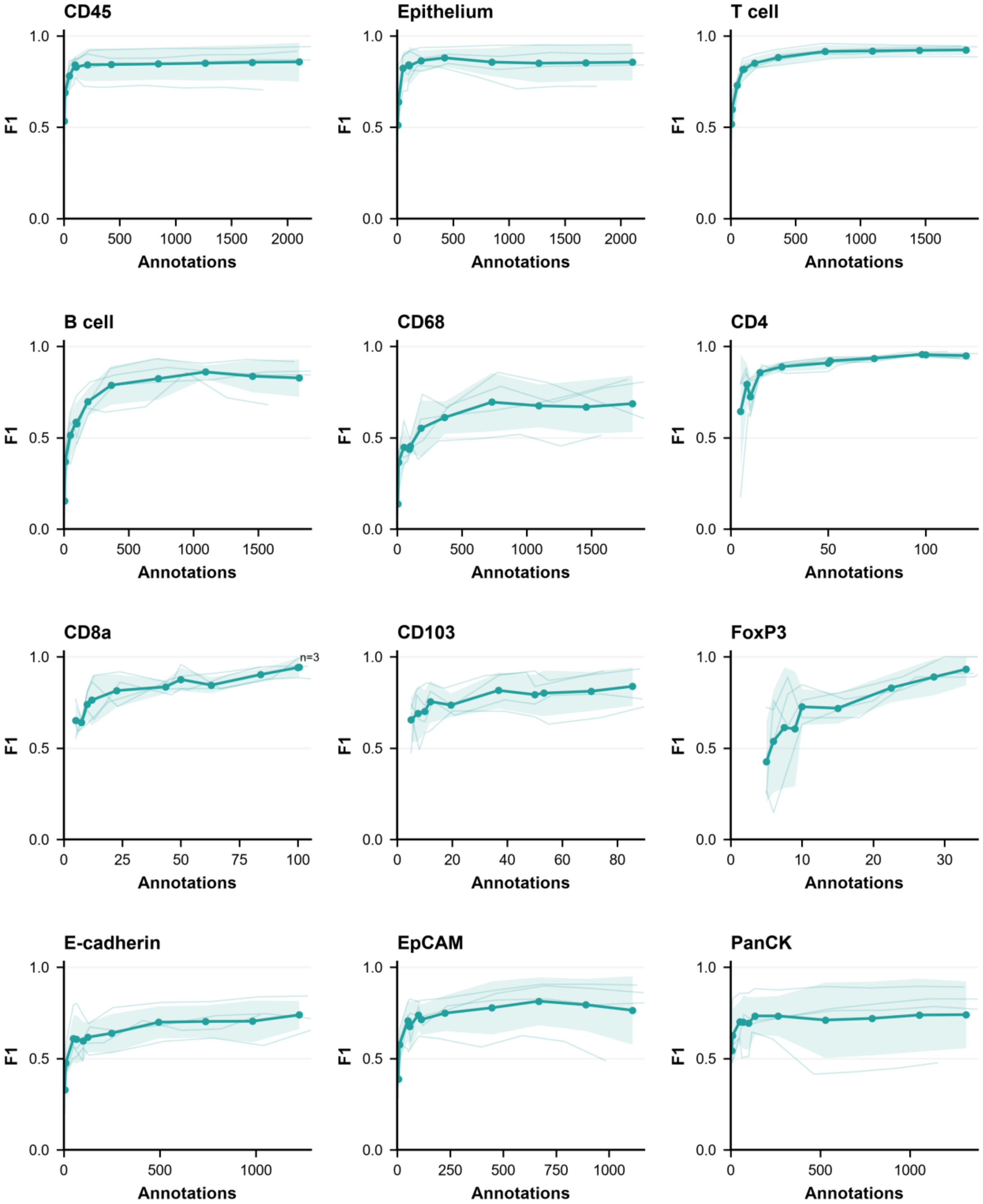


**Figure S4. Annotation learning curves for classification using unsupervised VAE features.** Held-out-patient F1 is plotted against the number of labeled training cells per marker or phenotype. Annotations train the classification readout, rather than the unsupervised encoder. Points show equal-patient means after averaging three random annotation draws; shading indicates ±1 between-patient SD, and faint lines show individual patients.

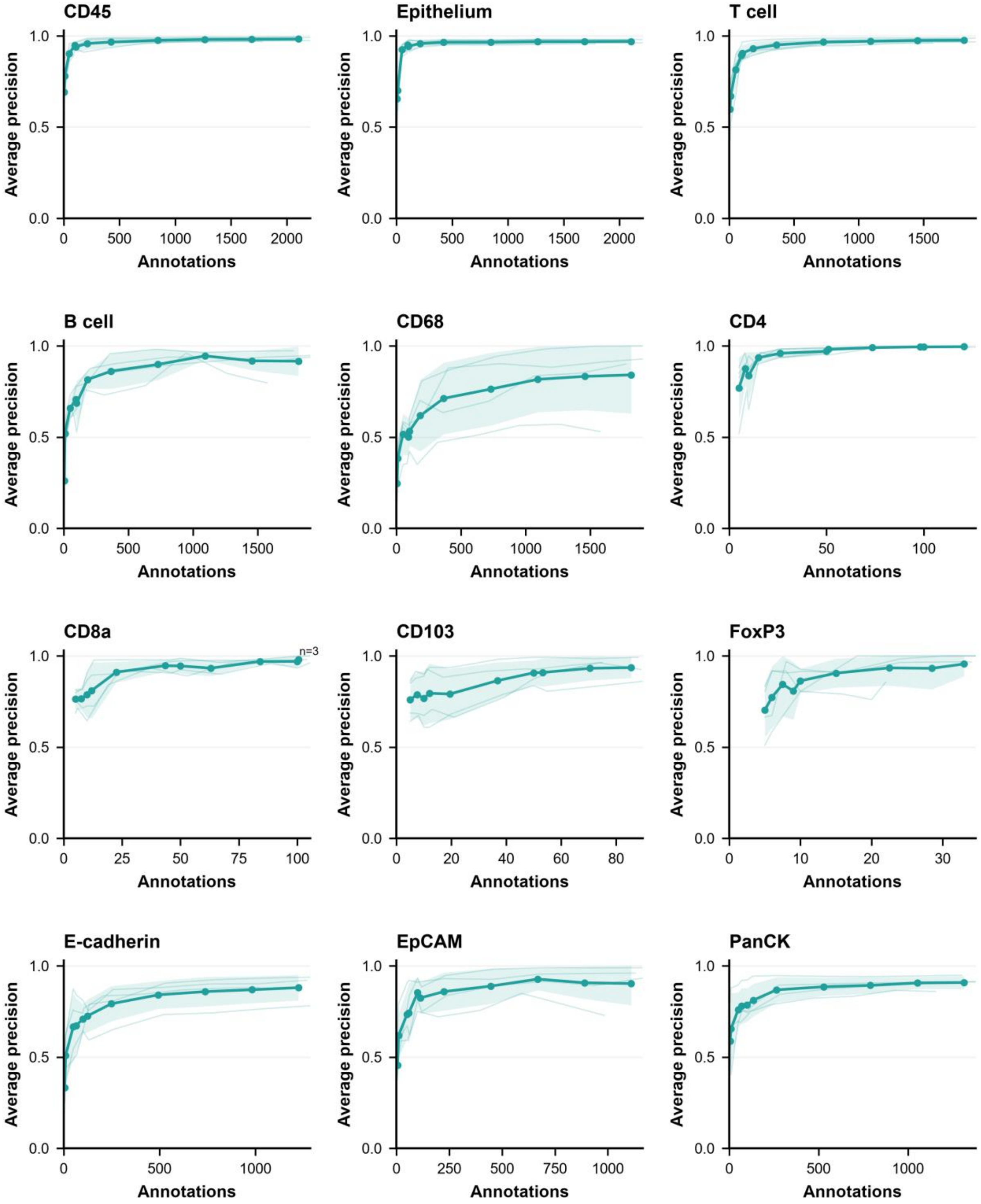


**Figure S5. Average-precision learning curves for classification using unsupervised VAE features.** Held-out-patient average precision is plotted against the number of labeled training cells, using the same selected models and annotation draws as Figure S4. Points show equal-patient means, shading indicates ±1 between-patient SD, and faint lines show individual patients. Labels indicate fewer than four evaluable patients.

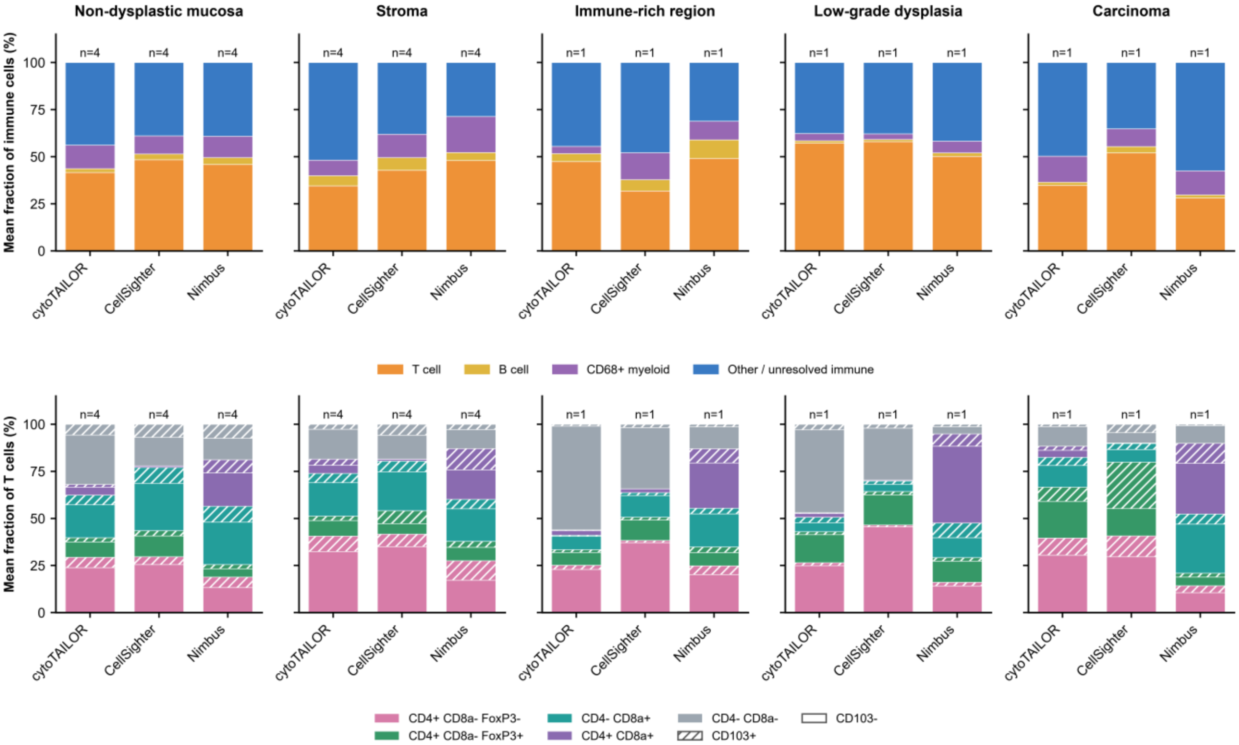



**Figure S6. Histological compartment composition estimated by cytoTAILOR, tuned CellSighter and tuned Nimbus.** Analyses include cells within each pathologist-defined compartment and its surrounding 20-μm margin. Stacked bars show mean patient proportions of immune lineages among predicted immune cells (top) and subtype profiles among predicted T cells (bottom). Colors distinguish the indicated populations; hatching denotes $CD103^{+}$. FoxP3 subdivides $CD4^{+}$, $CD8\alpha^{-}$ T cells. Values of n indicate patients with a nonzero denominator.

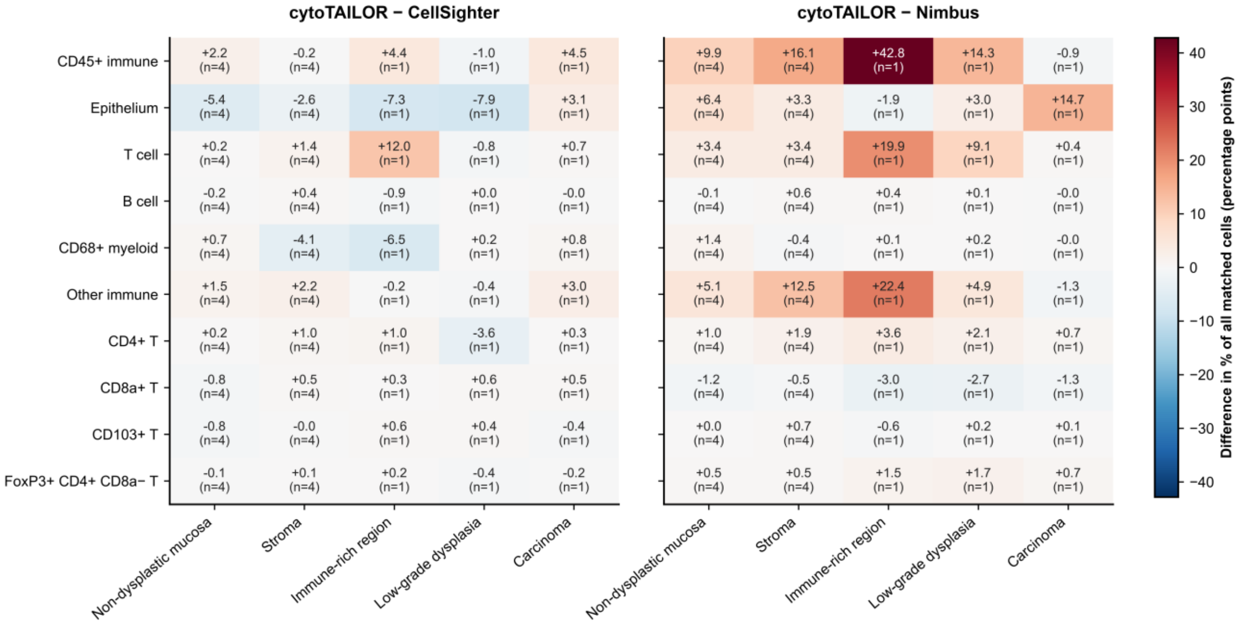


**Figure S7. Differences in compartment-specific phenotype frequencies between methods.** Heatmaps show paired patient mean differences for cytoTAILOR minus tuned CellSighter (left) or tuned Nimbus (right), expressed in percentage points among all matched cells within each compartment and its 20-μm margin. Red indicates higher frequencies with cytoTAILOR and blue indicates lower frequencies. Entries report mean differences and paired patient counts; these measure inter-method differences, not accuracy.
